# The CNeuroMod Dataset: Intensive Neuroimaging Across Diverse Tasks to Build Omnimodal Models of Individual Brains and Behaviour

**DOI:** 10.64898/2026.12.02.770826

**Authors:** Julie A. Boyle, Basile Pinsard, Marie St-Laurent, Himanshu Aggarwal, Pouya Bashivan, Isil P. Bilgin, Arnaud Bore, Valentina Borghesani, Simona M. Brambati, Julien Cohen-Adad, André Cyr, Emilie Dessureault, Elizabeth DuPre, Nicolas Farrugia, Eddy Fortier, Maëlle Freteault, Adrian Fuente, Alessandro T. Gifford, Yann Harel, Martin N. Hebart, Takuya Ito, Karim Jerbi, Xiaoxuan Lei, François Lespinasse, François Paugam, Marie-Ève Picard, Ana Fernanda Ponce, Motahareh Pourrahimi, Pierre Rainville, Pravish Sainath, Katja Seeliger, Bertrand Thirion, Mariya Toneva, Leila Wehbe, Lune Bellec

## Abstract

Artificial neural networks can be trained to imitate both the brain activity and the behaviour of an individual, a framework to study how the brain processes information and a possible route toward more robust AI. Imitating one person requires many hours of their brain and behavioural data, across many cognitive domains, yet existing deep neuroimaging resources each focus on a single domain. The Courtois NeuroMod (CNeuroMod) project was designed to fill this gap. Its aim is to train omnimodal models of each individual, which relate what the person sees and hears, the language they encounter, where they look, what they do and how their body responds to their brain activity. Over more than five years, 6 healthy adults were each scanned for an average of 183 hours of fMRI, across 23 datasets in six cognitive categories: movies, stories, videogame play recorded with a custom MRI-compatible controller, controlled paradigms with many trials, functional localizers, and anatomical and validation data. The 953 hours of 3T fMRI come with physiological recordings, eye tracking, and repeated anatomical scans of the brain and spinal cord, released in BIDS with preprocessing derivatives as versioned DataLad datasets, openly for five of the six participants. Magnetoencephalography (MEG) and electroencephalography (EEG) extensions are under way. Head motion was low, and both grey-matter volume and functional connectomes were stable within individuals across years, with connectomes remaining sensitive to cognitive context. Community uptake is already substantial and growing, spanning individual encoding models that predict brain responses to multimodal movies and generalize to new stimuli; models of the active brain, comparing artificial agents playing the same videogames with each participant’s gameplay and brain activity; brain decoding of perception and action; brain-informed training of AI models; cognitive neuroscience with annotated naturalistic stimuli; and foundation models of individual brains.

## Introduction

Brain encoding models are trained to predict neural activity directly from rich stimuli, using the representations of artificial neural networks (ANNs) as predictive features. Brain encoding has emerged as a powerful approach to study how the brain processes information (Yamins and DiCarlo, 2016; Schrimpf et al., 2020). Aligning artificial and biological representations through brain-augmented learning also shows early promise as a path toward more robust and generalizable AI, with models fine-tuned on brain activity demonstrating improved downstream task performance and faster learning from limited data (Bilgin et al., 2025).

The brain, however, is not a collection of independent modules. It is a multimodal, active system that continuously integrates perception, memory, language, and action. Building encoding models that capture this integrative capacity requires training data that spans a broad range of cognitive states and not just a single domain.

Classical large-scale neuroimaging initiatives have been designed for breadth, i.e. collecting data from thousands of subjects to enable population neuroscience and to train brain foundation models that generalize across participants. The Human Connectome Project (HCP) (Glasser et al., 2016; Barch et al., 2013) and UK Biobank (Miller et al., 2016) are flagship datasets in this category. Such datasets, however, typically offer shallow per-subject sampling, with about 2 hours of functional magnetic resonance imaging (fMRI) per participant in HCP and only 10 minutes in UK Biobank. Importantly, these datasets rely on a short, fixed battery of tasks administered identically to all participants, and therefore have limited coverage of cognitive states.

A parallel tradition has pursued depth: recording from a small number of individuals for many hours under rich, naturalistic conditions. Figure 1 summarizes per-subject data volume across the most prominent resources in this space, along several stimulus and task dimensions — static images, naturalistic video, audio, speech and text, videogame play, controlled tasks and resting state — as well as recording modalities (fMRI, EEG, MEG, iEEG) and physiological signals. Although existing deep neuroimaging resources have made major strides in individual coverage, each tends to optimize for depth within one specific cognitive domain, such as vision, language, or audition.

**Figure 1.**
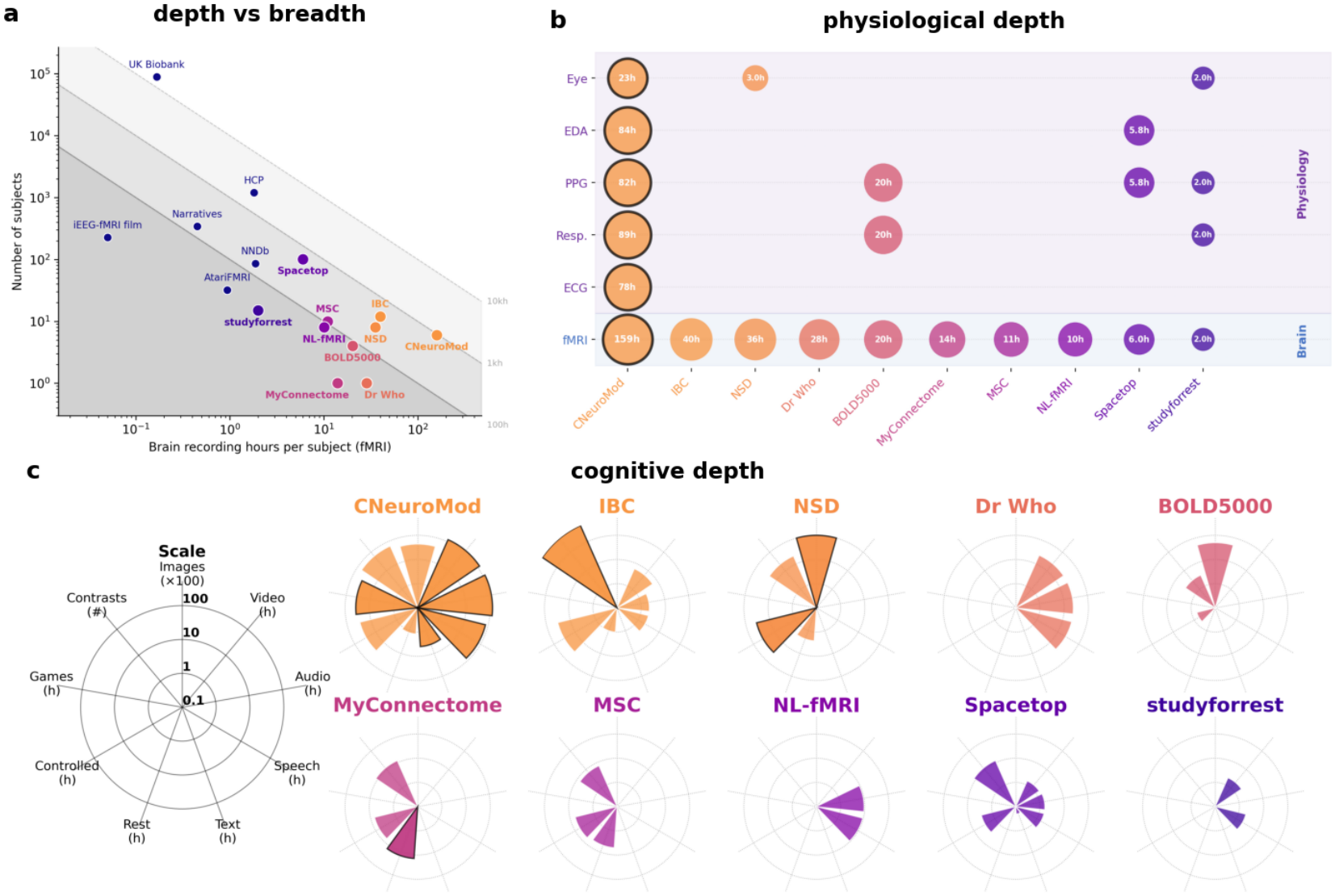
The dense NeuroAI dataset landscape. The ten datasets with the most fMRI hours per subject are colored by rank, from purple to orange (deepest); this color code is shared across panels. **(a)** Depth vs. breadth scatter plot: each dot is a neuroimaging dataset positioned by fMRI hours per subject (x-axis) and number of subjects (y-axis), both on log scales. Diagonal lines mark iso-total-hour contours (100, 1,000 and 10,000 h). CNeuroMod has the highest per-subject recording time of any dataset in the comparison. **(b)** Per-subject data volume of the ten deepest datasets for fMRI and physiological signals (eye tracking, EDA, PPG, respiration, ECG); bubble area scales logarithmically with data volume, and a black outline marks the largest dataset in each row. **(c)** Cognitive depth radar charts for the same ten datasets, showing per-subject coverage of unique images (×100), video, audio, speech and text stimuli, resting state, controlled tasks and videogame play (hours), and number of task contrasts, on a logarithmic radial scale (key at left); a black outline marks the largest dataset on each axis. Datasets: AtariFMRI (Tomov et al., 2023), BOLD5000 (Chang et al., 2019), Doctor Who (Seeliger et al., 2019), HCP (Barch et al., 2013), IBC (Ponce et al., 2026), iEEG-fMRI film (Berezutskaya et al., 2022), MSC (Gordon et al., 2017), MyConnectome (R. A. Poldrack et al., 2015), Narratives (Nastase et al., 2021), NL-fMRI (LeBel et al., 2023), NNDb (Aliko et al., 2020), NOD (G. Zhang et al., 2025), NSD (Allen et al., 2021), OmniMouse (Willeke et al., 2026), Sherlock MEG (Armeni et al., 2022), Spacetop (Jung et al., 2025), studyforrest (Hanke et al., 2016) and UK Biobank (Miller et al., 2016).

Covering many cognitive domains is, however, only part of the challenge. Brain foundation models labelled “omni”, such as BrainOmni (Xiao et al., 2025) and Brain-OF (Guo et al., 2026), unify EEG, MEG and fMRI by pooling recordings from many participants. A truly omnimodal model of an individual should also relate brain activity to the many data streams that measure perception and behaviour, such as eye movements, physiological responses and actions. Patching such streams together across retrospective datasets would raise major technical challenges, as differences between individuals and recording equipment would have to be reconciled, often with little or no overlap in the types of measurements collected. Intensive recordings of the same individuals, across many cognitive domains and with many simultaneous data streams, make such a model feasible, but no resource of this kind has yet been assembled.

The Courtois NeuroMod (CNeuroMod) project was designed to fill this gap. Over more than five years, 6 individuals were each scanned for an average of 183 hours of fMRI, across a rich collection of 23 datasets organized into six cognitive categories (Table 1): naturalistic movies and stories, videogame play — enabled by a custom fiber-optic controller developed specifically for the project (Harel, Cyr, et al., 2023) — densely sampled experimental paradigms (which we term *taskscapes*), standard functional localizers, and complementary anatomical, auditory and hardware validation data.

**Table 1.** Cognitive categories of the CNeuroMod datasets.

| Category | Description | Datasets |
|---|---|---|
| 🍿 Movies | Naturalistic viewing of feature films and TV series | movie10, friends, ood |
| 💬 Stories | Naturalistic narratives, lis-tened to as audiobooks or read word by word | harrypotter, petit-prince, narratives |
| 👾 Videogames | Active play of retro videogames with a custom MRI-compatible controller | shinobi, mario, mariostars, mario3, mario_eeg |
| 🔬 Taskscapes | Controlled experimental paradigms with many trials spread over many sessions | Taskscape-semantics (triplets), Taskscape-vision (things), Taskscape-emotions (emotion-videos), Taskscape-WM (multfs), Taskscape-music (mutemusic) |
| 🧭 Functional localizers | Standard tasks that map func-tional regions in each partici-pant | langlocalizer, floc, retinotopy, hcptrt |
| 🧰 Others | Anatomical, auditory and hardware validation data | hearing, anat, gamepad |

CNeuroMod stands out as the largest per-subject resource in the naturalistic video and videogame categories (Figure 1c), and as the most richly instrumented one across all physiological modalities (Figure 1b). The Stories category includes 7.8 hours of unique stories per participant, heard as audiobooks or read word by word, complemented by sessions in which participants recalled the stories. This exceeds the entire stimulus set of Narratives (4.65 hours) (Nastase et al., 2021), although the natural language dataset of LeBel et al. (2023) offers more hours of spoken stories per participant (9.3 hours).

The taskscapes category has multiple variants, each focused on a separate domain. The static image domain is currently the most developed in the field, and is dominated by the Natural Scenes Dataset (NSD) (Allen et al., 2021), which exposed each participant to up to 10,000 unique images (1,000 of which were shared across participants) drawn from the COCO database of complex scenes (Lin et al., 2014). CNeuroMod `things` offers 4,320 unique images per participant, each shown three times and drawn from 720 object categories of the THINGS initiative (Martin N. Hebart et al., 2019; St-Laurent et al., 2026). This is on par with BOLD5000 (Chang et al., 2019), and complements THINGS-fMRI, which samples the same object concepts (Martin N Hebart et al., 2023). Other CNeuroMod taskscapes similarly probe a systematic stimulus–task space: visual working memory (`multfs`, with more than 400 distinct task conditions crossing 12 task rules with a factorial set of stimulus features, each with at least five correct repetitions), semantic word representation (`triplets`), musical imagery (`mutemusic`, with 60 familiar and unfamiliar music tracks per participant, interrupted by silent gaps and each presented three times) and emotions (`emotion-videos`, with 1,888 short silent videos, each shown once). With the exception of `emotion-videos`, which builds on the emotion-evoking video set of Cowen and Keltner (2017) and its fMRI study by Horikawa et al. (2020), these domains have rarely been probed at this scale.

The functional localizers cover the seven task domains of the HCP (Barch et al., 2013), with 13 to 18 repetitions of the full battery per participant, complemented by visual (`floc`, `retinotopy`) and language (`langlocalizer`, crossing reading and listening with English and French over three sessions) localizers, for a total of 61 canonical contrasts. Finally, the remaining datasets document the project itself: longitudinal anatomical and spinal cord MRI (`anat`) (Boudreau et al., 2025), the validation of the custom videogame controller (`gamepad`) and repeated clinical audiology tests around scan sessions (`hearing`), which showed that years of scanning with hearing protection did not damage participants’ hearing (Fortier et al., 2025).

CNeuroMod therefore pushes the frontier in some domains, most notably videogames, and matches existing resources in others. What sets it apart is that all of these domains, from movies and stories to videogames, taskscapes and localizers, were sampled in the same individuals, making it the most cognitively diverse intensive individual neuroimaging resource to date (Figure 1a). This paper describes the full CNeuroMod dataset. We present the design and rationale of the 23 datasets, provide evidence of high data quality across participants and modalities, and point to dedicated companion publications examining quality within each specific facet of the collection. We close with an overview of the many uses this dataset enables, from brain encoding and decoding to brain-augmented learning, multidomain cognitive modeling, and beyond.

## Data Overview

The CNeuroMod databank comprises 23 datasets acquired across 6 deeply-sampled participants (`sub-01`–`sub-06`), spanning naturalistic movie and audiobook listening, videogame play, controlled cognitive localizers and continuous-recognition paradigms. After summary statistics, the datasets are described one by one, grouped into the six cognitive categories of Table 1.

### Summary Statistics

The databank totals 953 hours of fMRI across all participants and datasets, or 183 hours per subject on average. Physiological recordings accompany most fMRI sessions. The hours below are usable hours, i.e. run duration weighted by the fraction of valid PhysPrep quality-control windows, so they are lower than the hours acquired; run-level availability is on the release dashboard. In total there are 470 hours of ECG, 535 hours of respiration, 491 hours of photoplethysmography and 504 hours of electrodermal activity, alongside 136 hours of eye tracking wherever the in-scanner eye tracker was available.

Per-participant availability of each dataset is listed on the release dashboard. One dataset withholds content by design: `friends` releases the stimuli for season 7 but keeps the corresponding fMRI responses held out as an in-distribution test set for encoding-model benchmarks, including the Algonauts Project 2025 Challenge.

#### Dataset maturity

Datasets are released at different stages, so each carries a maturity rating, maintained by hand in its `dataset_info.yaml`. A *validation paper* is a dedicated paper testing that the dataset carries its intended signal; the common quality metrics alone do not count. *Substantial reuse* means at least three papers using the dataset. The ladder has four levels: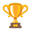 Reference datasets have a validation paper and substantial reuse; 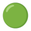 Stable datasets have one or the other; 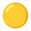 Beta datasets are complete (all planned participants released, fMRIPrep derivatives, README) but neither validated nor substantially reused yet; 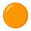 Alpha datasets fall short of that, being not fully acquired or released, or missing a README. At the time of writing, 12 of the 23 datasets are rated Stable or Reference, 5 Beta and 6 Alpha. Each dataset’s rating is shown beneath its name below.

| Level | Datasets |
|---|---|
| 🏆 Reference | anat |
| 🟢 Stable | floc, friends, gamepad, hcptrt, hearing, mario, movie10, ood, retinotopy, shinobi, things |
| 🟡 Beta | harrypotter, langlocalizer, multfs, mutemusic, petit-prince |
| 🟠 Alpha | emotion-videos, mario3, mario_eeg, mar-iostars, narratives, triplets |

### 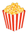 Movies

#### movie10

##### Maturity: 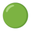 Stable

Six participants watched four feature-length programmes cut into roughly ten-minute segments, for about 10 hours of functional data per participant (Gifford et al., 2025): *The Bourne Supremacy* (Greengrass, 2004), *The Wolf of Wall Street* (Scorsese, 2013), *Hidden Figures* (Melfi, 2016; shown twice) and the BBC nature documentary *Life* (2009; shown twice; disc one, episodes “Challenges of Life”, “Reptiles and Amphibians” and “Mammals”).

#### friends

##### Maturity: 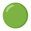 Stable

This dataset contains fMRI data acquired while six CNeuroMod participants watched episodes of the American sitcom *Friends* (seasons 1–7) in English, with brain responses synchronized to visual frames, audio samples and time-stamped transcripts. It has served as a benchmark corpus for multimodal movie-encoding challenges (Gifford et al., 2025).

#### ood

##### *Maturity:* 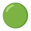 Stable

The `ood` dataset contains audiovisual stimuli that are out-of-distribution compared to other movie datasets, to test the generalization of brain encoding models. It comprises six sources spanning genre, style and language: a black-and-white film without speech (*The Pawn Shop*, Chaplin, 1916), a hand-drawn animated film (*Princess Mononoke*, Miyazaki, 1997), a French-language children’s television programme (*Passe-Partout*, Lachance, 1979), a nature documentary (*Planet Earth*, BBC, 2006; edited to show landscapes only), a neo-noir crime comedy (*Pulp Fiction*, Tarantino, 1994) and an abstract, minimalist animated short (*World of Tomorrow*, Hertzfeldt, 2015). Each source was cut into two segments of about 10 minutes, and each segment was shown once over two sessions. The dataset was held out as the out-of-distribution test set for the Algonauts 2025 Challenge (Gifford et al., 2025), and it remains an active test set on Codabench.

### 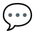 Stories

#### harrypotter

##### Maturity: 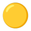 Beta

Five participants read Chapter 9 of *Harry Potter and the Sorcerer’s Stone*, presented word by word at 2 Hz across seven runs in a single session (Toneva, Mitchell, and Wehbe, 2022), using the same stimuli as the separate fMRI dataset reported by Wehbe et al. (2014).

#### petit-prince

##### Maturity: 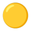 Beta

Participants listened to the audiobook of Antoine de Saint-Exupéry’s *Le Petit Prince*, a story also used in the multilingual Le Petit Prince fMRI corpus (Li et al., 2022) and in the IBC dataset (Ponce et al., 2026). Each participant heard the full audiobook once in French and once in English, in 9 sections per language over 3 sessions, with the order of languages counterbalanced across participants. Deep-sampled bilingual participants thus complement the cross-sectional corpus.

#### narratives

##### Maturity: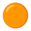 Alpha

Participants listened to spoken narratives in the scanner, drawn from the Narratives collection (Nastase et al., 2021): eight stories totalling about 102 minutes. Each story’s listening run is followed by a spoken free recall and a recency judgment. The full set is repeated three times over 12 sessions.

### 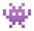Videogames

#### shinobi

##### Maturity: 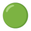 Stable

Four CNeuroMod participants played *Shinobi III: Return of the Ninja Master* (Sega, 1993) in-scanner across three levels selected for the relative homogeneity of their core mechanics (Harel, Pinsard, et al., 2026a). Participants also completed behavioural-only at-home training sessions before scanning, documented separately as the `shinobi/training` asset.

#### mario

##### Maturity: 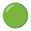 Stable

Five CNeuroMod participants played *Super Mario Bros*. (Nintendo, 1985) in-scanner across 22 of the game’s original levels, in a structured discovery phase followed by a longer practice phase of randomly selected levels (Paugam, Pinsard, St-Laurent, et al., 2025). Prior gameplay experience varied across participants, from no videogame experience to regular players who had already completed the game.

#### mariostars

##### Maturity: 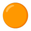 Alpha

After completing `mario`, the same five participants played in-scanner the *Super Mario Bros*. remake included in *Super Mario All-Stars* (Nintendo, 1993), on the same 22 levels. Level layouts, enemies and items are essentially unchanged, while graphics and sound are entirely redone for the Super Nintendo, so the dataset tests how brain and behavioural models generalize across visual and auditory renderings of the same game. There is no discovery phase: all sessions follow the `mario` practice design, with levels in pseudo-random order. The dataset is not yet publicly released: a subset of the fMRI data will be released for the Algonauts Project 2027 Challenge, and another subset serves as the challenge’s validation set.

#### mario3

##### Maturity: 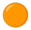 Alpha

After `mario` and `mariostars`, the same five participants played *Super Mario Bros. 3* (Nintendo, 1988) in-scanner across 80 levels of the game’s eight worlds, including fortresses and airships with their boss fights. As in `mario`, a discovery phase (each level once, in game order) was followed by a practice phase of levels in pseudo-random order. The game keeps the character and core controls of `mario` but adds new mechanics, such as suits with new abilities, P-Switches and auto-scrolling levels, as well as longer and more varied levels, so the dataset tests how models generalize to new game mechanics. Unlike `mario` and `mariostars`, each life is stored as its own replay file. The dataset is not yet publicly released: a subset of the fMRI data will be released for the Algonauts Project 2027 Challenge, and another subset serves as the challenge’s validation set.

#### mario_eeg

##### Maturity: 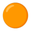 Alpha

Electroencephalography was recorded outside the scanner while participants played *Super Mario Bros*. Detailed documentation of this dataset is forthcoming.

### 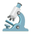 Taskscapes

#### Taskscape-semantics (triplets)

##### Maturity: 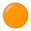 Alpha

Participants viewed 1,588 English words arranged in 709 triplets and performed two tasks: rating the familiarity of single words on a three-point scale, and picking the semantic odd one out of a triplet, with stimuli repeated across sessions. The stimuli follow the semantic-association benchmark of Borghesani et al. (2023). The dataset is described in Bilgin et al. (in preparation).

#### Taskscape-vision (things)

##### Maturity: 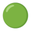 Stable

Four participants completed 33–36 fMRI sessions of a continuous-recognition task with images drawn from 720 categories of the THINGS dataset (St-Laurent et al., 2026). Each run presented 60 trials with a 2.98 s image followed by a 1.49 s inter-stimulus interval, while participants maintained central fixation; each image was seen three times across sessions.

#### Taskscape-emotions (emotion-videos)

##### Maturity: 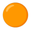 Alpha

Five participants (`sub-01`, `sub-02`, `sub-03`, `sub-05`, `sub-06`) watched 1,888 short silent video clips from the database of Cowen and Keltner (2017), which evoke a broad range of affective states and were normed by an independent sample on 34 emotion categories and 14 affective dimensions (no ratings were collected from CNeuroMod participants). Of the 2,185 clips in the database, those longer than 20 s and those with extreme content (e.g. pornography, murder, animal abuse) were discarded. Each clip was shown once, over 36 runs of 8 min 20 s spread across six to seven sessions, with 45 to 65 clips per run separated by a jittered inter-trial interval of 3 to 6 s. Participants were only asked to keep their eyes open and fixate a marker shown before each clip, which also served for eye-tracking drift correction. Clip order within a run was shared across participants, while run order was randomized per participant. Cardiac, respiratory and electrodermal signals and eye-tracking were recorded throughout.

#### Taskscape-WM (multfs)

##### Maturity: 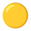 Beta

Five participants (`sub-01`, `sub-02`, `sub-03`, `sub-05`, `sub-06`) performed 12 structured visual working-memory tasks over 16 scanning sessions, after one behavioural training session. The stimuli are eight photorealistic renderings of 3D models, crossing two object categories (faces and buses), two identities per category and two viewpoints, each shown at one of two screen locations (left or right). The tasks apply a small set of working-memory operations to location, category or identity: a delayed match-to-sample task on location, run in every session as a reference for session-to-session variability; three 1-back tasks; two contextual decision-making tasks, in which the outcome of a first comparison selects the feature used for a second one; and six interleaved delayed match-to-sample tasks, crossing two interleaving patterns (ABAB, ABBA) with the three features. Each stimulus lasts one TR (1.49 s), and each session comprises seven runs. Every ordered pair of consecutive stimuli occurs at least five times per participant (1,808 trials in total), yielding more than 400 distinct task conditions (task rule crossed with a single stimulus or a pair of consecutive stimuli), each with at least five correct-trial repetitions. This factorial design dissociates task rule, stimulus content and their interaction, for representational similarity analysis, brain encoding and generalization across tasks and individuals. Accuracy was high for the 1-back (94.6%) and interleaved (93.3%) tasks and lower for contextual decision-making (77.8%). Cardiac, respiratory and electrodermal signals and eye-tracking were recorded throughout.

#### Taskscape-music (mutemusic)

##### Maturity: 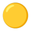 Beta

Five participants (`sub-01`, `sub-02`, `sub-03`, `sub-05`, `sub-06`) listened to familiar and unfamiliar music tracks in which parts of the audio had been replaced by silence, and imagined the continuation of the music during the silent gaps, a paradigm adapted from Kraemer et al. (2005) (Freteault, 2025). From a pool of 75 tracks spanning three categories (songs with lyrics, orchestral music, and video game music, partly drawn from the games played in `mario` and `shinobi`), each participant heard 60 tracks, half rated familiar and half unfamiliar during a pre-scan assessment. Each track excerpt (45 s to 1 min 15 s) included two to four silences of 4–6 s, and each of the six ten-track playlists was presented three times. After each track, participants rated the vividness of their imagery on a five-point scale, and they completed questionnaires on auditory imagery and musical sophistication.

### 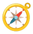 Functional localizers

#### langlocalizer

##### Maturity: 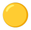 Beta

Four participants (`sub-01`, `sub-02`, `sub-03`, `sub-05`), all right-handed and fluent in English and French (two native speakers of each), completed three sessions of standard language localizers from the Fedorenko lab, one week apart. Each session comprised two runs of each of four block-design tasks, interleaved with other CNeuroMod tasks: reading English sentences versus non-word sequences (Fedorenko et al., 2010); listening to English passages versus acoustically degraded versions of the same passages (Scott, Gallée, and Fedorenko, 2016); and two versions of the *Alice in Wonderland* localizer, in English and in French, contrasting intact passages with degraded passages and passages in an unfamiliar language (Tamil) (Malik-Moraleda et al., 2022). Crossing modality (reading versus listening) and language (English versus French) within the same individuals, with three repetitions of the full protocol, separates differences in the topography of the language network between participants from variability within a participant across sessions, modalities and languages. Subject-specific language regions of interest derived from these data will be distributed with the atlases in `anat`. The dataset is described in Bilgin et al. (in preparation), a paper separate from the one on `triplets`.

#### floc

##### Maturity: 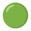 Stable

Four participants (`sub-01`, `sub-02`, `sub-03`, `sub-05`) completed six sessions of a functional localizer task designed to identify brain regions that respond preferentially to specific stimulus categories, adapting the Stanford VPN lab’s fLoc task (Stigliani, Weiner, and Grill-Spector, 2015; St-Laurent et al., 2026).

#### retinotopy

##### Maturity: 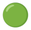 Stable

Four participants completed multiple sessions of a retinotopy task adapted from Kay et al. (2013), designed to derive population receptive field properties at the voxel level and to delineate regions of interest in early visual cortex (St-Laurent et al., 2026). Each session comprised three runs using ring, bar and wedge apertures drawn from Human Connectome Project retinotopy stimuli, with participants fixating centrally and responding to a colour-change detection task.

#### hcptrt

##### Maturity: 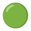 Stable

Participants repeated the functional localizers developed by the Human Connectome Project 15 times each, accumulating approximately 10 hours of functional data per subject across seven tasks adapted from the HCP task-fMRI protocol (Barch et al., 2013; Rastegarnia et al., 2023). Sessions typically combined either two repetitions of the HCP localizers, or one resting-state run and one HCP localizer run.

### 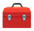Others

#### hearing

##### Maturity: 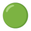 Stable

All six participants underwent clinical audiology tests over about 1.5 years, run by a trained audiologist, to check that repeated scanning with hearing protection did not damage their hearing (Fortier, 2023; Fortier et al., 2025). After baseline tests in January–February 2021, hearing was measured immediately before and after a scan session, to capture temporary threshold shifts, and again two to seven days later, to capture lasting changes against baseline. Each session started with a check of the outer and middle ear, followed by tympanometry, ipsilateral stapedial reflexes, pure-tone audiometry over the standard (0.25–8 kHz) and extended high-frequency (9–20 kHz) ranges, distortion product otoacoustic emissions and their growth function, transient-evoked otoacoustic emissions, and a matrix speech-in-noise test in French and English. Otoacoustic emissions probe outer hair cell function and can reveal subclinical changes before thresholds shift. The number of hearing sessions ranges from 4 (`sub-04`, who suspended scanning during the protocol) to 18 (`sub-05`, who has a pre-existing hearing impairment and was followed with an intensive five-week audiometry protocol). The data are behavioural only, stored as one BIDS-like task per test.

#### anat

##### Maturity: 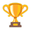 Reference

The `anat` dataset comprises longitudinal anatomical and upper-spinal-cord MRI collected at roughly four sessions per year to monitor structural stability over the course of the study (Boudreau et al., 2025). Cortical flat maps and quantitative measures such as gray-matter morphometry, tractography and myelination can be derived from the FreeSurfer derivatives it provides.

#### gamepad

##### Maturity: 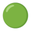 Stable

This dataset validates the CNeuroMod videogame controller, an open-source, fiber-optic, MRI-compatible game controller designed by the project’s engineering team (Harel, Cyr, et al., 2023), comparing it against a commercial SNES-like controller across alternating mock-scanner and MRI sessions.

## Data Acquisition

### Participants

Six healthy adults (3 female and 3 male; ages 31–47 at recruitment in 2018) consented to participate in the Courtois NeuroMod project for a minimum of five years. All participants were right-handed and reported good general health. Three were native francophones, one a native anglophone, and two were bilingual (English and French). Participants were excluded if they had visual or auditory impairments that would prevent perceiving stimuli in the scanner, major psychiatric or neurological conditions, or did not meet standard MRI and MEG exclusion criteria; all were required to have advanced English comprehension. Participants were scanned one to two times per week, except during personal holidays, illness, or periods of scanner unavailability. All procedures were approved by the ethics board of the CIUSSS du Centre-Sud-de-l’île-de-Montréal, and all participants provided written informed consent.

### MRI Acquisition

#### Scanner and setup

All MRI data were collected at the Unité de Neuroimagerie Fonctionnelle (UNF), located at the Centre de Recherche de l’Institut Universitaire de Gériatrie de Montréal (CRIUGM), affiliated with the Université de Montréal. The scanner is a Siemens Prisma Fit (3T), equipped with a 2-channel transmit body coil and a 64-channel receive head/neck coil.

To minimize head motion, each participant wore a custom-fitted polystyrene foam headcase manufactured by Caseforge, milled from a 3D surface scan of the participant’s head and shaped to fit the 64-channel coil. The full recording setup is summarized in Figure 3.

#### Functional MRI

Functional MRI data were acquired using an accelerated simultaneous multi-slice gradient echo-planar imaging (EPI) sequence (Xu et al., 2013) developed at the Center for Magnetic Resonance Research (CMRR), University of Minnesota, as part of the Human Connectome Project (Glasser et al., 2016). The sequence was obtained through a concept-to-production (C2P) agreement and run with the following parameters: slice acceleration factor = 4, TR = 1.49 s, TE = 37 ms, flip angle = 52°, voxel size = 2 × 2 × 2 mm, 60 slices, acquisition matrix 96 × 96. At the start of each session, a short acquisition (3 volumes) with reversed phase-encoding direction was collected to enable retrospective correction of B0 field inhomogeneity-induced distortions.

#### Brain anatomical MRI

Dedicated anatomical sessions were conducted approximately four times per year. Each session began with a 21 s localizer scan, followed by:

- T1-weighted MPRAGE 3D sagittal (6:38 min; TR = 2.4 s, TE = 2.2 ms, flip angle = 8°, 0.8 mm isotropic, R = 2)
- T2-weighted FSE (SPACE) 3D sagittal (5:57 min; TR = 3.2 s, TE = 563 ms, 0.8 mm isotropic, R = 2)
- Diffusion-weighted 2D axial (4:04 min; TR = 2.3 s, TE = 82 ms, flip angle = 78°, 57 slices, 2 mm isotropic, SMS = 3, b-max = 3000 s/mm^2^; repeated with reversed phase-encoding for distortion correction)
- Gradient-echo magnetization transfer (MT) 3D (3:34 min; TR = 28 ms, TE = 3.3 ms, flip angle = 6°, 1.5 mm isotropic)
- Gradient-echo proton density (PD) 3D (same parameters as MT, without the MT pulse)
- Gradient-echo T1-weighted 3D (same parameters as MT, except TR = 18 ms, flip angle = 20°)
- MP2RAGE 3D (7:26 min; TR = 4 s, TE = 1.51 ms, TI1 = 700 ms, TI2 = 1500 ms, flip angle 1 = 7°, flip angle 2 = 5°, 1.2 mm isotropic, R = 2)
- Susceptibility-weighted 3D (4:54 min; TR = 27 ms, TE = 20 ms, flip angle = 15°)

#### Spinal cord anatomical MRI

Spinal cord sessions followed the community spine-generic standard protocol (Cohen-Adad et al., 2021) and were acquired during the same dedicated anatomical sessions as brain data. The protocol included T1-weighted (3D sagittal, 1.0 mm isotropic), T2-weighted (3D sagittal, 0.8 mm isotropic), diffusion-weighted (2D axial, cardiac-gated, 0.9 × 0.9 × 0.5 mm), magnetization transfer, proton density, T1-weighted, and multi-echo gradient-echo (3D axial, 0.9 × 0.9 × 0.5 mm) sequences. Full acquisition parameters are documented in the BIDS dataset metadata.

### Stimulus Delivery

Visual stimuli were projected onto a screen in the MRI room using an Epson Powerlite L615U projector via a waveguide. For most datasets, audio was delivered via S15 MRI-compatible earphone inserts (Sensimetrics), with a custom impulse response applied online using a finite impulse response filter to correct for headphone frequency response. Sound was amplified using an AudioSource AMP100V amplifier located in the control room.

Two successive hearing protection configurations were used across the project. The initial setup combined S15 earphone inserts, disposable Comply canal tips (NRR 29 dB), and modified commercial earmuffs (NRR 27 dB; Stanley) trimmed to fit inside the head coil. This setup was used for the `hcptrt`, `movie10`, `friends` seasons 1–4, and `shinobi` datasets. It was subsequently replaced due to pressure discomfort during extended sessions. The current setup uses S15 earphone inserts with custom-sized Comply canal tips selected per participant, combined with memory foam headphone rings (Brainwavz Audio), and was used from `friends` season 5 onward.

Task stimuli were presented using a custom overlay built on top of PsychoPy (Peirce et al., 2019) for all datasets except `hcptrt`, for which E-Prime scripts adapted from the Human Connectome Project were used. Stimulus scripts are publicly available at https://github.com/courtois-neuromod/task_stimuli.

### Physiological Recordings

During all scanning sessions, physiological signals were recorded using a Biopac M160 MRI-compatible system at 10,000 Hz, synchronized to the MRI scanner via trigger pulses and monitored with AcqKnowledge software. The following signals were recorded:

- **Cardiac (photoplethysmograph):** A Biopac TSD200-MRI photoplethysmogram transducer placed on the foot or toe provided beat-by-beat heart rate estimates.
- **Electrocardiogram:** Three MRI-compatible electrodes placed on the lower left rib cage recorded cardiac electrical activity.
- **Skin conductance:** Two electrodes applied to the sole and ankle of the foot recorded electrodermal activity.
- **Respiration:** In most datasets, respiration was measured with a Biopac TSD221-MRI respiratory effort transducer connected to a DA100-C amplifier. The respiration hardware changed during the project: a custom MRI-compatible respiration belt, consisting of a blood pressure cuff, a pressure sensor (MPXV5004GC7U, NXP) and flexible tubing, measured thoracic pressure via an analog input to the Biopac system in a subset of sessions; the device used for each recording is documented in the BIDS physiology metadata of each dataset.

In later datasets (eye-tracking column of Figure 2), eye movements and pupil dilation were recorded using a high-speed infrared camera (MRC Systems) with illuminating IR LEDs; gaze data were processed with Pupil open-source software.

**Figure 2.**
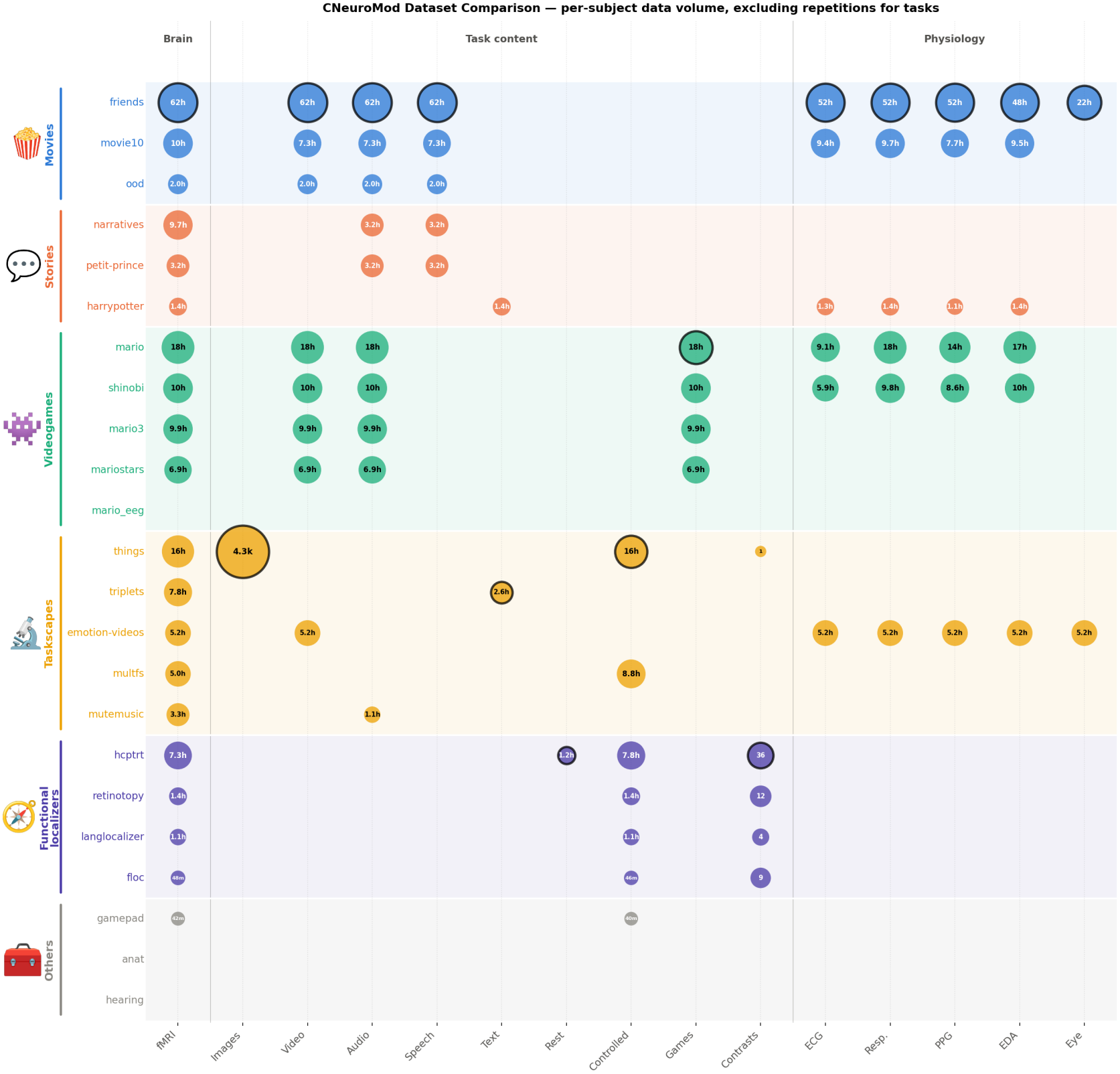
Per-subject data volume across CNeuroMod datasets. Rows are individual datasets, grouped and colored by the six cognitive categories of Table 1. Columns group brain recordings (fMRI), task content (images, video, audio, speech, text, resting state, controlled tasks, videogames and contrasts) and physiology (ECG, respiration, photoplethysmography, electrodermal activity, eye tracking). Bubble labels give hours of unique per-subject content, excluding stimulus repetitions, or counts for images and contrasts; bubble area grows with the logarithm of that value. A black outline marks the largest value in each column.

**Figure 3.**
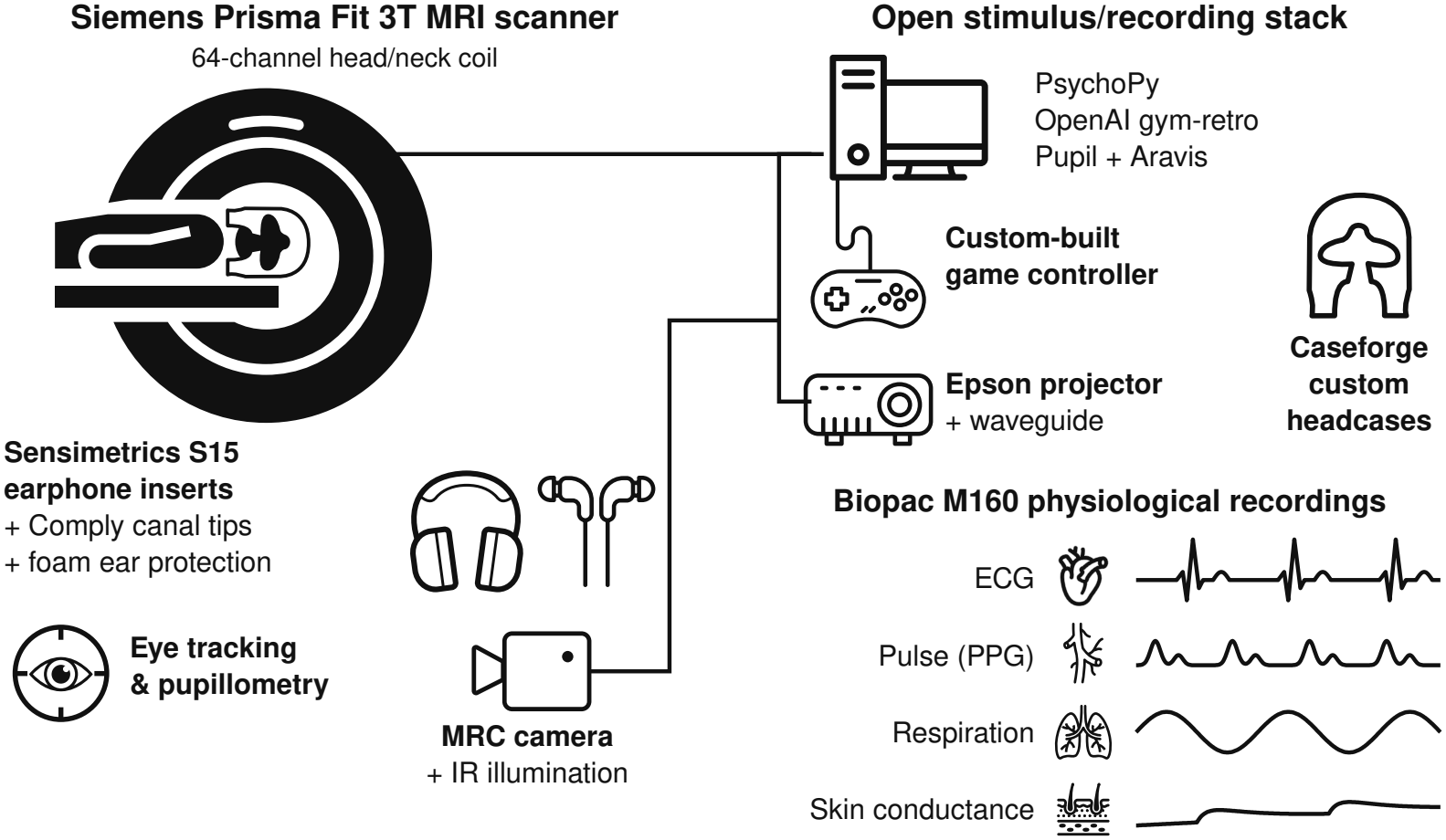
MRI recording setup. Participants were scanned on a Siemens Prisma Fit 3T scanner wearing a custom Caseforge headcase. Visual stimuli were projected through a waveguide, audio was delivered through Sensimetrics S15 earphone inserts with hearing protection, and gaze and pupil size were tracked with an MRC infrared camera. Responses in videogame tasks were collected with a custom-built MRI-compatible game controller. Cardiac (ECG and photoplethysmography), respiratory and electrodermal signals were recorded with a Biopac M160 system. Stimulus presentation and recording ran on an open software stack (PsychoPy, OpenAI gym-retro, Pupil, Aravis).

## Data Record

All CNeuroMod data are distributed as DataLad repositories hosted on GitHub under the courtois-neuromod organisation. The master meta-repository, `cneuromod.all`, tracks all datasets and their derivatives as git submodules following YODA principles. Full technical documentation is available at docs.cneuromod.ca. Data are released under a CC0 license.

### Repository structure

`cneuromod.all` is a DataLad YODA meta-repository with one git submodule per data component. Each experimental paradigm occupies a top-level folder (e.g., `friends/`, `hcptrt/`, `anat/`), which in turn contains independent submodules for each data component:

| Submodule suffix | Contents |
|---|---|
| <dataset>/bids | Raw BIDS data |
| <dataset>/fmriprep | fMRIPrep preprocessing derivatives |
| <dataset>/mriqc | MRIQC quality-control reports |
| <dataset>/physprep | Physiological preprocessing derivatives |
| <dataset>/<other> | Dataset-specific additional content |

Most data files are git-annex symlinks and must be explicitly retrieved with `datalad get`. Cloning the meta-repository fetches only metadata (git history, file pointers); data files are downloaded on demand. Recursive installation of submodules should be avoided, as submodules re-expose their own sub-submodules at differing versions for provenance tracking.

Most assets also carry the code and container images used to generate them, and the command that produced each output was recorded with `datalad run`; see Code Availability for details and current limitations.

For example, the `friends` dataset (participants watching the sitcom *Friends*) exposes `friends/bids` (raw data), `friends/fmriprep` and `friends/mriqc` (preprocessing and quality-control derivatives), and `friends/physprep` (processed physiological recordings). Dataset-specific submodules follow the same convention — e.g. `shinobi/training` for behavioural-only at-home gameplay by the same four participants as the `shinobi` neuroimaging dataset, or `things/glm` and `things/glmsingle` for first-level model estimates. A full description of what each dataset contains is given in Data Overview.

### BIDS compliance

All functional and anatomical neuroimaging data are formatted according to the Brain Imaging Data Structure (BIDS) specification. Multi-contrast and quantitative anatomical sequences follow the quantitative MRI extension, now part of the BIDS specification (Karakuzu et al., 2022). One deviation remains: spinal cord images carry a `bp-cspine` (body part) entity, adopted from a draft extension proposal, to distinguish them from brain anatomical images acquired with the same contrasts. This entity is not part of the current specification, which provides a `voi-<label>` (volume of interest) entity for the same purpose, and these files are listed in `.bidsignore`.

Session indices (`ses-001`, `ses-002`, …) reflect the order of data acquisition; the number of runs, tasks, and their order within a session vary across participants. A small number of session indices are skipped where an entire session was discarded for scanning issues.

All images covering the face — collected as part of the longitudinal anatomical protocol (`anat/bids`)— were anonymised by zeroing the face, teeth, and ear regions with a custom mask warped from MNI space.

### Derivatives and companion assets

Table 2 lists which derivatives and companion assets are available for each dataset; they are described below.

**Table 2.**
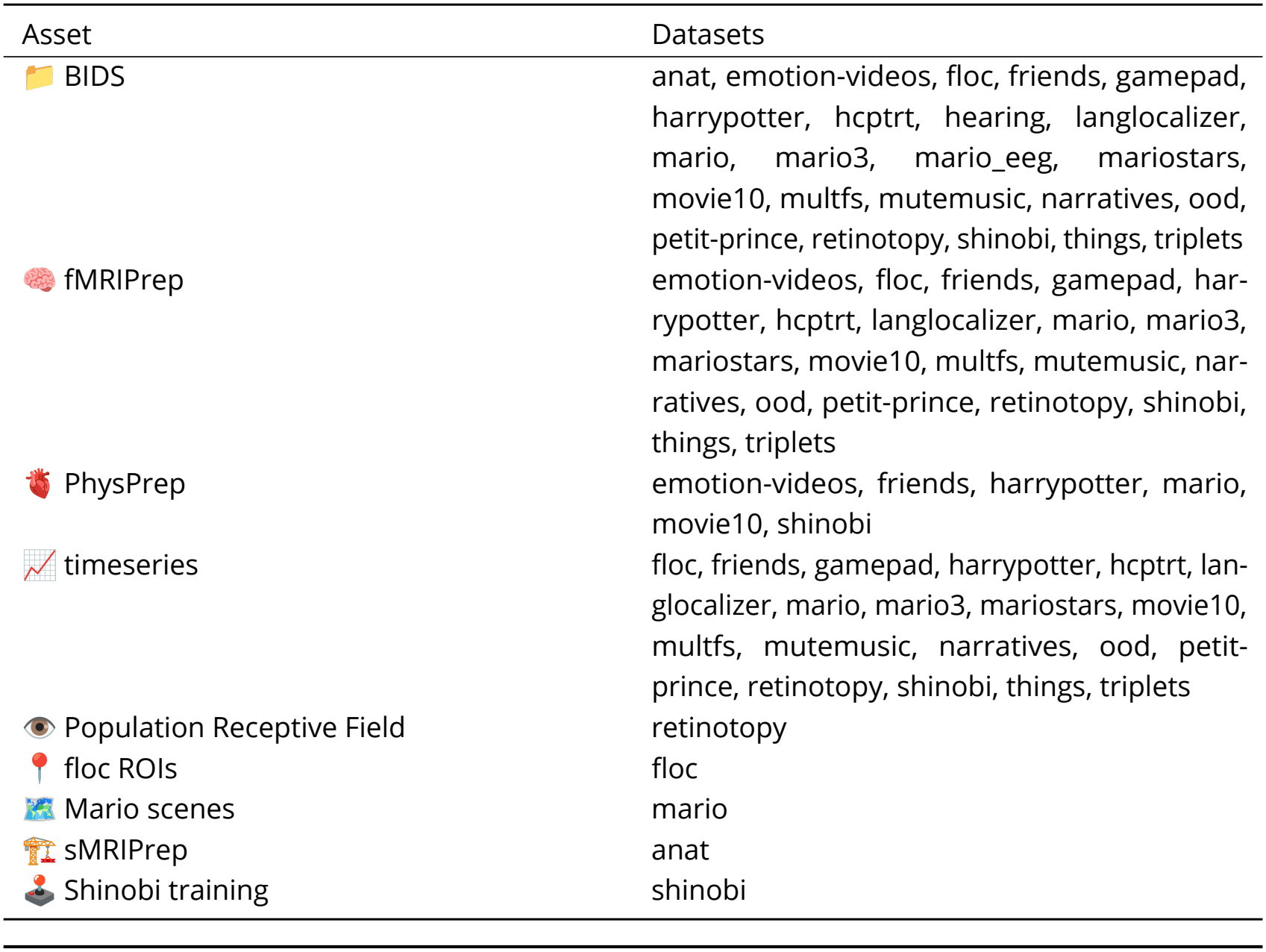
Derivatives and companion assets available for each CNeuroMod dataset.

| Asset | Datasets |
|---|---|
| 📁 BIDS | anat, emotion-videos, floc, friends, gamepad, harrypotter, hcptrt, hearing, langlocalizer, mario, mario3, mario_eeg, mariostars, movie10, multfs, mutemusic, narratives, ood, petit-prince, retinotopy, shinobi, things, triplets |
| 🧠 fMRIPrep | emotion-videos, floc, friends, gamepad, har-rypotter, hcptrt, langlocalizer, mario, mario3, mariostars, movie10, multfs, mutemusic, nar-ratives, ood, petit-prince, retinotopy, shinobi, things, triplets |
| 🫀 PhysPrep | emotion-videos, friends, harrypotter, mario, movie10, shinobi |
| 📈 timeseries | floc, friends, gamepad, harrypotter, hcptrt, lan-glocalizer, mario, mario3, mariostars, movie10, multfs, mutemusic, narratives, ood, petit-prince, retinotopy, shinobi, things, triplets |
| 👁️ Population Receptive Field | retinotopy |
| 📍 floc ROIs | floc |
| 🗺️ Mario scenes | mario |
| 🏗️ sMRIPrep | anat |
| 🕹️ Shinobi training | shinobi |

#### fMRIPrep

Functional data were preprocessed using fMRIPrep 20.2.5 (Esteban, Markiewicz, et al., 2019) via an anatomical fast-track using sMRIPrep output (`--anat-derivatives`), ensuring a consistent anatomical basis across all functional datasets. The `--ignore slicetiming` flag was used. Outputs are provided in three spaces: native T1w, volumetric MNI152NLin2009cAsym, and surface-based fsLR-den-91k (grayordinates). Each functional run yields:

- `*_desc-preproc_bold.nii.gz` — preprocessed BOLD timeseries
- `*_boldref.nii.gz` — single-volume BOLD reference
- `*_desc-brain_mask.nii.gz` — brain mask
- `*_desc-confounds_timeseries.tsv` — confound regressors (motion parameters, CompCor components, global signals, framewise displacement, DVARS)

#### sMRIPrep / FreeSurfer

Anatomical processing used sMRIPrep and FreeSurfer in both cross-sectional and longitudinal modes, providing cortical surface reconstructions, segmentations, and subject-specific atlases. Cortical flat maps are available via PyCortex surfaces (`anat/pycortex`).

#### PhysPrep

Physiological signals were preprocessed using the CNeuroMod PhysPrep pipeline (Picard, Lespinasse, and Pinsard, 2026), integrating Phys2Bids, NeuroKit2, and Systole. Outputs per run include:

- `*_physio.tsv.gz` / `*_physio.json` — raw segmented biosignals (in `<dataset>/bids`)
- `*_desc-preproc_physio.tsv.gz` — filtered and cleaned timeseries
- `*_desc-physio_events.tsv` — sparse extracted features (peaks, troughs, SCRs)
- `*_desc-quality.json` — run-level quality assessment (pass/fail per modality)

#### Parcellated timeseries

fMRI timeseries capturing local BOLD fluctuations were extracted from the fMRIPrep derivatives with the cneuromod_extract_tseries library. Signal is standardized, detrended, smoothed, masked, vectorized and saved as 2D arrays suitable for machine-learning pipelines.

#### Population receptive fields

Voxel-wise population receptive fields were estimated from the `retinotopy` dataset with the analyzePRF MATLAB toolbox (commit `a3ac908`, based on release 1.6) in MATLAB R2021a.

#### Floc ROIs

Subject-specific functional regions of interest were derived from the `floc` dataset using a first-level GLM with Kanwisher-group parcels as spatial priors.

#### Mario scenes

The 22 *Super Mario Bros*. levels used in `mario` are partitioned into 313 short scenes (≈15 per level), each annotated with game-design pattern labels, forming the atomic unit of analysis for behavioral and neural studies of gameplay.

### Data access and versioning

Five of the six participants have consented to fully open sharing; access to the complete databank requires a registered-access data transfer agreement. `cneuromod.all` uses yearly release tags to pin a specific state of all submodule pointers, enabling exact reproduction of prior analyses. See Data Availability for deposit locations, license terms, access procedure, and download instructions.

## Technical Validation

### fMRI data quality

Functional image quality was assessed with MRIQC (Esteban, Birman, et al., 2017), computed per run on the raw BOLD data. We report head-motion and temporal signal-to-noise ratio (tSNR) image-quality metrics (IQMs) across the 5,905 functional runs with released MRIQC derivatives, spanning 18 datasets, 6 participants, and 1,205 unique dataset × subject × session combinations. The 3 remaining datasets (anat, emotion-videos, and mario) have no BOLD MRIQC derivatives available yet and are excluded from this analysis; the numbers below therefore describe the datasets with released MRIQC derivatives, not the full collection. No pass/fail threshold is applied anywhere in this analysis and no run is excluded — the distributions below describe the released data as-is.

Head motion, summarized as mean framewise displacement (FD) per run (Power et al., 2012), was low overall: median 0.144 mm (mean 0.145, SD 0.058, range 0.045–0.480 mm across runs). 0 runs exceeded a mean FD of 0.5 mm, and 866 runs (14.7%) exceeded 0.2 mm. At the volume level (3,641 runs with MRIQC framewise-displacement timeseries available), a median of 21.4% of volumes per run exceeded 0.2 mm and a median of 0.5% exceeded 0.5 mm (means 23.1% and 2.1%). Motion varied about 2.3-fold across participants — sub-03 and sub-04 showed the lowest motion (median FD 0.077 and 0.084 mm), sub-02 and sub-06 the highest (0.173 and 0.181 mm) — while sub-01 and sub-05 fell in between (0.124 and 0.142 mm). Motion also varied systematically with task demands: passive paradigms such as floc, movie10, and hcptrt had the lowest median FD (0.111–0.118 mm), while the video-game datasets mariostars, shinobi, and mario3 had the highest (0.177–0.206 mm), consistent with the additional head movement associated with active gameplay.

Temporal SNR followed the inverse pattern: median 30.2 across runs (mean 29.9, SD 5.0, range 11.5–42.4), with a strong negative correlation between per-run mean FD and tSNR (Pearson r = -0.74, Spearman ρ= -0.74) — runs and participants with more motion have correspondingly lower tSNR. Per-subject median tSNR ranged from 27.6 (sub-06) to 34.9 (sub-03), and per-dataset median tSNR from 22.3 (shinobi) to 33.0 (hcptrt), with the lowest values again in the video-game datasets (shinobi, mario3, and mariostars).

Regional tSNR was further characterized by averaging per-run tSNR maps within each participant’s own combined Schaefer-1000/7-network cortical (Schaefer et al., 2018; Yeo et al., 2011), Tian-S3 subcortical (Tian et al., 2020), and Nettekoven cerebellar (Nettekoven et al., 2024) atlas, defined in MNI space at the functional resolution, and collapsed to 11 region groups. This analysis covers 5,753 runs from 18 datasets (floc, friends, gamepad, harrypotter, hcptrt, langlocalizer, mario, mario3, mariostars, movie10, mutemusic, narratives, ood, petit-prince, retinotopy, shinobi, things, and triplets) and 6 participants; multfs has no per-run tSNR maps yet. Median tSNR was lowest in the Limbic network (17.2 — orbitofrontal and ventral-temporal cortex) and in subcortical structures and cerebellum (thalamus 26.5, caudate 27.1, putamen 27.5, cerebellum 28.8), and highest in the other cortical networks (Dorsal Attention 42.2, Control 39.6, Salience/Ventral Attention 39.3, Somatomotor 39.2, Default 37.4, Visual 33.8). This ordering reflects the expected susceptibility-dropout pattern of gradient-echo EPI near air-tissue interfaces, a property of the acquisition geometry rather than of CNeuroMod specifically; users of ventral-temporal, orbitofrontal, or deep subcortical signal should budget for reduced tSNR in these regions.

Taken together, these metrics indicate low and stable head motion and adequate temporal signal quality across the released functional runs, with expected, interpretable variation across participants, tasks, and brain regions. The main limitation of this analysis is its restriction to datasets and participants with released MRIQC and tSNR derivatives, and it will be extended as further derivatives become publicly available.

### Stability of brain structure

Grey-matter volume was tracked across the repeated anatomical sessions of each participant to establish how stable brain structure is over the course of the project. Volumes were taken from the longitudinal FreeSurfer stream (M. Reuter et al., 2012), which processes every session against an unbiased within-subject template, for the 6 participants (5–15 sessions each, 76 in total): the 68 Desikan cortical regions (Desikan et al., 2006) (surface-based grey-matter volume), 14 subcortical structures and the 2 cerebellar cortices (Fischl et al., 2002) (partial-volume-corrected volumes), 84 regions in all. Each cortical region was labelled by the Yeo 7-network (Yeo et al., 2011) covering most of its voxels in the participant’s native space, using the Schaefer 1000-parcel atlas (Schaefer et al., 2018); this label only groups regions for display and summary, and the volume is always that of the whole region. Each volume was expressed as a percent deviation from that participant’s own mean for the region. Acquisition dates are not part of this analysis, so sessions are ordered by acquisition but no time interval between them is assumed. A complementary assessment of the longitudinal reproducibility of quantitative MRI biomarkers in the same participants is reported in Boudreau et al. (2025).

Within-subject variation in grey-matter volume is an order of magnitude smaller than variation between participants (Figure 5, panel D). The coefficient of variation (CV) of a region across a participant’s sessions, averaged over participants, is smaller than the CV of participants’ mean volumes in all 84 of 84 regions, with medians over regions of 1.4% within subjects and 11.7% between subjects. Network medians range from 0.75% (cerebellum) to 2.66% (Limbic) within subjects, against 7.34% (cerebellum) to 15.56% (Salience/Ventral Attention) between subjects. The Dorsal Attention network (2 regions), the Control network (3) and the cerebellum (2) hold too few regions for their rank in this ordering to be robust.

Superimposed on this stability is a small and consistent decline in volume across sessions. Averaged over participants, volume falls in every network between the first session and session 13 (the last one reached by at least five participants), by 1.0 (subcortex) to 3.1 (Control) percentage points — e.g., from +1.45% to -1.16% in the Default network (Figure 5, panel B). The decline is present in each participant: least-squares slopes of volume over all regions are negative in 6 of 6 participants, from -0.10% per session (sub-01) to -0.21% per session (sub-03, sub-04) (panel C), and 52 of 54 participant × network trajectories decline. The exceptions, Dorsal Attention and subcortex (+0.04 and +0.03% per session), come from sub-04, who has only 5 sessions. This design cannot separate the possible causes of the decline — ageing, scanner changes, or processing — so we report only its size and consistency. Over years of repeated scanning, it remains small relative to differences between individuals, so each participant’s anatomy provides a stable reference for the longitudinal functional data.

### Stability and state dependence of fMRI measures

Session-level within-network functional connectomes were computed from the parcellated BOLD timeseries of `cneuromod.all`, using the cneuromod2026 parcellation — 1,134 parcels combining a Schaefer cortical parcellation (Schaefer et al., 2018), grouped into the 7 Yeo cortical networks (Yeo et al., 2011), a Tian subcortical parcellation (Tian et al., 2020), and a Nettekoven cerebellar parcellation (Nettekoven et al., 2024). Runs were z-scored individually and concatenated within a session, and connectomes were estimated independently within each network (Pearson correlation of parcel timeseries, Fisher-z transformed). Session-pair similarity is the Pearson correlation between two sessions’ Fisher-z edge vectors within a network, and bins of session pairs are summarized by their median similarity. Connectomes were computed for all 1,277 available sessions across 19 datasets; unless stated otherwise, the analyses below use the 684 sessions from 13 datasets (friends, harrypotter, hcptrt, mario, mario3, mariostars, movie10, multfs, mutemusic, narratives, ood, petitprince, and shinobi) carrying at least 30 minutes of usable data, covering all six participants. This 30-minute gate removes floc, gamepad, langlocalizer, retinotopy, things, and triplets entirely, and weighs most on the video-game datasets, where head motion is highest: after discounting high-motion volumes, the median `mario3` session carries 18 minutes of usable data, and only 11 of 90 `mario3` sessions (and 15 of 51 `mariostars` sessions) pass it.

Within-subject connectome similarity in `friends` — the most task-homogeneous dataset — declines gently and monotonically with the number of seasons separating two sessions, the only time axis available since sessions carry no acquisition dates (Figure 6, panel A). The decline over a 5-season lag ranges from 0.019 (cerebellum) to 0.044 (Limbic) — e.g., 0.956 to 0.935 in the Visual network — while the between-subject floor (median across networks) barely moves, from 0.572 to 0.565. The decline is consistent across individuals: averaged over networks, within-subject similarity drops by 2–4% across the available season lags in each of the 6 participants (panel B), and it is present in 54 of 54 network × participant combinations. Drift over years of scanning is therefore small relative to the gap between individuals; the design cannot attribute it to a specific cause (e.g., scanner drift versus ageing).

Connectome similarity is also sensitive to cognitive context. Across four session-pair types, the ordering within-subject/within-dataset >within-subject/between-dataset >between-subject/within-dataset >between-subject/between-dataset holds in 9 of 9 networks (e.g., Visual 0.95/0.78/0.69/0.62; Default 0.94/0.73/0.56/0.46; Figure 6, panel D). Similarity increases with session duration, and the 30-minute gate only partly balances the bins: the median pair minimum duration is 2,628 and 2,590 s for the two within-dataset bins against 2,250 and 2,278 s for the two between-dataset bins (a 15% imbalance), so part of the between-dataset drop may reflect duration rather than cognitive state. The within-domain analyses below address this directly.

Similarity also varies by network quality. The Limbic network has both the lowest median tSNR (16.8) and the lowest within-subject similarity (0.857), and the cerebellum (28.7; 0.934) and subcortex (26.9; 0.896) sit below most cortical networks on both measures (Figure 6, panel C). Per-network tSNR is available for 1,184 sessions from 17 datasets, which only partly overlap the gated sessions used for similarity; with nine network-level points, this panel establishes an ordering rather than a quantitative tSNR–similarity relationship.

As a robustness check on the state-dependence result, restricting the “different task” comparison to a swap within a single stimulus domain still yields within-subject/within-task similarity exceeding within-subject/between-task similarity in all 9 networks for 5 of 5 domains (Figure 6, panels E–I). The gap, averaged across networks, is 0.025 for movies (friends and movie10, with each season or film treated as a task; 326 sessions), 0.034 for video games (mario, mario3, mariostars, and shinobi; 164 sessions), 0.079 for taskscapes — tasks that systematically explore a stimulus space (multfs, things, and triplets; 328 sessions), 0.108 for stories (harrypotter and petit-prince; 19 sessions), and 0.130 for functional localizers (floc, hcptrt, langlocalizer, and retinotopy; 114 sessions). In the movie domain the within- and between-title pairs are matched in duration (median pair minimum duration 2,654 vs. 2,652 s), so the persistence of the gap there cannot be a duration artifact. The gap is smallest for movies, where “different task” means a different film rather than a different kind of activity, and grows as the tasks being swapped become more dissimilar — although this gradient also mixes task dissimilarity with how finely tasks are defined (title for movies, dataset elsewhere). Three caveats apply: the stories domain rests on only 19 sessions and is suggestive rather than conclusive; the taskscape and localizer domains each reduce to a single dataset under the 30-minute gate and are therefore shown without it; and the localizer between-task pairs are much shorter than the within-task pairs (median pair minimum duration 502 vs. 1,745 s), so part of that gap reflects duration. Stratifying session pairs by head motion or by tSNR does not change any of these orderings (not shown).

### Dataset-specific validation

The analyses above apply a common set of metrics to every dataset. Several datasets, as well as the stimuli and equipment used to acquire them, have also been validated individually in dedicated papers. These papers test what generic quality metrics cannot, namely whether each dataset carries the signal it was designed to capture. They check task-evoked responses in the expected regions, test-retest reliability within each individual, behavioural performance, stimulus properties and participant safety. Table 3 lists these papers, grouped by the cognitive categories of Table 1, and their key findings are summarized below. Studies that use the data to answer research questions, such as benchmarks and brain encoding models, are reviewed separately in Usage Notes.

**Table 3.** Dedicated validation papers for CNeuroMod datasets.

| Category | Dataset(s) | Reference | What was validated |
|---|---|---|---|
| 👾 Videogames | shinobi | Harel, Pinsard, et al. (2026b) | Event-related maps, session-to-session reproducibility and decoding of in-game events |
| 🔬 Taskscapes | things | St-Laurent et al. (2026) | Recognition memory performance, fixation, head motion, noise ceilings, single-image category selectivity |
| 🔬 Taskscapes | triplets | Borghesani et al. (2023) | Stimulus set of the triplets dataset: se-mantic triplets with human similarity judg-ments |
| 🧭 Functional localiz-ers | floc, retinotopy | St-Laurent et al. (2026) | Category-selective re-gions (FFA, EBA, PPA) and early visual areas (V1–V3) in each partic-ipant |
| 🧭 Functional localiz-ers | hcptrt | Rastegarnia et al. (2023) | Single-volume decod-ing of 21 HCP task con-ditions within each in-dividual |
| 🧰 Others | anat | Boudreau et al. (2025) | Longitudinal re-producibility of quantitative brain and spinal-cord MRI |
| 🧰 Others | hearing | Fortier et al. (2025) | Hearing safety of repeated scanning (pure-tone audiom-etry, otoacoustic emissions) |
| 🧰 Others | gamepad | Harel, Cyr, et al. (2023) | MRI/MEG compatibil-ity, response latency and independent re-production of the con-troller |

#### 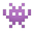 Videogames

Active gameplay is the most demanding condition in the databank for data quality: it has the highest head motion and lowest tSNR of all datasets (Figure 4). The `shinobi` data paper shows that the signal survives. In `shinobi`, four participants played for a combined 32 hours (more than 7 hours each), and gameplay events were annotated automatically from the emulator’s memory states (Harel, Pinsard, et al., 2026b). Activation maps for player actions and game feedback engaged visual, motor, executive and limbic systems. Within-participant reproducibility of event responses across sessions was robust (r ≈ 0.25–0.55), even for rare events, while between-participant correlations were much lower, pointing to participant-specific signatures. Multivoxel patterns discriminated in-game events with accuracy typically around or above 90%.

#### 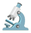 Taskscapes

`things` is the most thoroughly characterized of the controlled datasets (St-Laurent et al., 2026). Response rates ranged from 91% to over 99% across participants, and recognition memory was above chance in every participant (d′ from 1.54 to 1.90). Recognition was better for images repeated within a session than across sessions. Eye tracking showed high fixation compliance in three of four participants. Most frames had less than 0.1 mm framewise displacement. Voxelwise noise ceilings were highest in V1–V3 and in the FFA, EBA and PPA, with maximum values between 54% and 74% of variance across participants. Within category-selective cortex, image-wise responses organized by semantic category, and single voxels in each participant’s FFA, EBA and PPA showed the expected face and scene preferences for individual images. Successful recognition evoked repetition suppression in visual cortex and enhanced prefrontal and parietal activity.

The `triplets` stimulus set comes from the Three Terms Task, a published benchmark of 10,107 word triplets. Human similarity judgments from 1,322 raters were collected for the 2,255 triplets on which language-model embeddings disagreed (Borghesani et al., 2023). This validates the stimuli of the `triplets` fMRI dataset.

#### 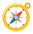 Functional localizers

`floc` and `retinotopy` were acquired to delineate regions of interest in each participant and were validated together with `things` (St-Laurent et al., 2026). They yielded subject-specific category-selective regions for faces, bodies and scenes, and V1–V3 from population receptive field mapping. `hcptrt` repeats the full HCP task battery in each participant. Using about 7 hours of fMRI per participant, decoders classified single fMRI volumes into 21 conditions with 57–67% accuracy, approaching the 76% reached by group-level models trained on more than 1,000 hours of data from the original HCP sample (Rastegarnia et al., 2023). Accuracy dropped substantially across participants, so the decoders learned individual-specific features, and feature importance maps highlighted the regions expected for each cognitive domain.

#### 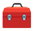 Others

For `anat`, longitudinal reproducibility over up to 10 sessions in 3 years was near perfect for brain quantitative MRI (Boudreau et al., 2025). T1 (MP2RAGE), fractional anisotropy, mean diffusivity and radial diffusivity all reached ICC ≈ 1 with a within-subject coefficient of variation below 1%. In the spinal cord, cross-sectional area reached ICC ≈ 1 (wCV 2.4%) and T1 MTsat reached ICC 0.7 (wCV 6.9%). These results complement the grey matter volume stability reported above (Figure 5).

The `hearing` data confirm that the protocol itself is safe for participants (Fortier et al., 2025). Over 1.5 years of weekly scanning with hearing protection, pure-tone thresholds and otoacoustic emission amplitudes did not change between immediately before and after a scan, nor between baseline and a delay of two to seven days after scanning.

Finally, `gamepad` validates the custom fiber-optic videogame controller used in all videogame datasets (Harel, Cyr, et al., 2023). Button-press latencies did not differ between the scanner and a mock setting, and in most comparisons a gamepad task did not significantly increase head motion relative to control tasks. The controller did not degrade fMRI tSNR (80.9 with the controller versus 78.1 without), and it left the MEG noise covariance unchanged (r = 0.95 between recordings before and after installation; p = 0.14). A second team built the controller independently from the open documentation.

#### Ongoing and forthcoming validation

This section will be extended in future versions of this paper. Dedicated validation papers for `mario`, `mariostars` and Taskscape-WM (`multfs`) are in preparation, and others are planned. Until they are released, the remaining datasets, including all movie and story datasets, are validated only by the common metrics reported above. Dedicated papers on the physiological recordings and on eye tracking are also in preparation and will validate signal quality and usable yield for these modalities. In addition, a common automated pipeline will validate every dataset in the same way. It connects each dataset’s released assets to a shared data-loading framework, tests the temporal alignment between stimulus, behavioural, physiological and BOLD streams, and trains simple encoding models from basic state annotations of the stimuli and tasks. Each model is compared against a series of control baselines, so that every dataset receives the same test that it carries stimulus-driven signal, independent of model architecture.

#### Summary of dataset maturity

Validation status is summarised by the maturity rating of each dataset (see Data Overview), which requires a dedicated validation paper, testing that the dataset carries its intended signal, for the highest ratings; the common quality metrics above do not suffice on their own. Of the 23 datasets, 8 have a dedicated validation paper (anat, floc, gamepad, hcptrt, hearing, retinotopy, shinobi, and things), described above. Another 4 (friends, mario, movie10, and ood) are rated Stable on reuse alone, and are validated only by the common metrics. The 5 Beta and 6 Alpha datasets are the targets of the forthcoming validation work described above.

## Usage Notes

The CNeuroMod dataset has been used in a growing body of research spanning brain encoding, brain decoding, cognitive neuroscience, and AI alignment with neural data. This section provides an overview of key research directions enabled by the dataset and practical guidance for new users.

### 1. Individual Brain Encoding Models

CNeuroMod has emerged as a key resource for building multimodal encoding models of individual brains, accelerated by the Algonauts Project 2025 Challenge. This open competition invited participants to predict fMRI responses in 1,000 cortical parcels from multimodal movie features. Training used about 65 hours of movies, watched by each of four participants: seasons 1–6 of `friends` and the four `movie10` films. Brain responses were withheld for two test sets: season 7 of `friends` (in distribution) and six out-of-distribution videos (`ood`), the latter deciding the winners (Gifford et al., 2025).

The top-ranked entries, all multimodal, were closely matched on the out-of-distribution films. TRIBE, ranked first, combined pretrained text, audio and video foundation models with a multimodal AI-to-brain transformer, and reached a mean parcel-wise correlation of 0.320 on the held-out season and 0.215 on the out-of-distribution films. Its ablations showed that unimodal models reliably predict their own sensory networks but are systematically outperformed by the multimodal model in high-level associative cortices (d’Ascoli, Rapin, Benchetrit, Banville, et al., 2026). The second- and third-ranked models, built on transformers and on recurrent networks, scored 0.210 and 0.209 on the out-of-distribution films (Schad et al., 2025; Eren, Kucukahmetler, and Scherf, 2025), and further entries replicated these levels of performance across a wide range of architectures (Villanueva et al., 2025; He and Leong, 2025; Corsico et al., 2025; Scholz et al., 2025). The benchmark has remained open after the challenge closed. MIRAGE, submitted to the official evaluation platform after the competition, replaced the separate unimodal feature extractors with a single natively multimodal foundation model, and an ensemble of its models reached 0.323 on the held-out season and 0.227 on the out-of-distribution films, above the top challenge entries (Gokce, AlKhamissi, and Schrimpf, 2026).

Brain encoding can also be combined with models of the brain’s own dynamics. Individual auto-regressive models of BOLD dynamics trained on movie watching kept improving with more data, with no complete saturation at 9 hours of training data. They generalized to other video stimuli and to resting state, and their predicted dynamics reproduced classical functional connectivity networks (Paugam, Pinsard, Lajoie, et al., 2024). NeuroWorld brings the two together in a “brain world model”: a latent brain state evolves auto-regressively, driven only by past brain activity and by the stimulus seen so far, and is decoded back into individual fMRI responses (Dong et al., 2026). Under this strictly causal protocol, starting from a single observed fMRI time point, it predicted the next 20 time points of the Algonauts 2025 data more accurately than causal versions of TRIBE-style encoders, and degraded only slowly over rollouts of up to 2.5 minutes.

### 2. Brain Encoding Models of the Active Brain

Videogames extend brain encoding to active, goal-directed behaviour. In `shinobi` and `mario`, participants play with an MRI-compatible controller (Harel, Cyr, et al., 2023), and every frame and button press is recorded alongside fMRI. Behaviour this rich can be learned by an artificial agent, which can then be asked to imitate both a participant’s play and that participant’s brain activity.

In `shinobi`, agents trained by imitation learning to reproduce one participant’s play style predicted that participant’s brain activity better than agents trained on other participants’ gameplay or than control models, most strongly in somatosensory, attention and visual networks (Kemtur et al., 2023). Videogames thus support personalized models of behaviour and brain at once.

Gameplay can also be described without an agent. Annotations of player actions and game feedback, extracted automatically from the emulator’s memory states, predicted activity in visual, motor, executive and limbic systems (Harel, Pinsard, et al., 2026b). This makes event-related analyses of complex play possible without manual coding.

Fitting the brain is not enough: models must also generalize. In `mario`, agents trained from scratch with reinforcement learning, imitation learning or a vision objective were compared on brain encoding (Paugam, Pinsard, St-Laurent, et al., 2025). Reinforcement learning had a small advantage, but an untrained network of the same architecture came close, and all models generalized poorly to new levels. `mario` is therefore a benchmark for the robustness and out-of-distribution generalization of brain encoding models in active tasks. Its high-resolution gameplay also supports a continual-learning benchmark comparing human and agent learning trajectories (Harel, Bellec, et al., 2025).

### 3. Towards Better AI with Neural Data

Brain encoding uses AI models to explain the brain. The reverse question is whether brain data can improve AI models. Neuroscience has been proposed as a source of inductive biases for more robust and safer AI, and fine-tuning AI systems directly on brain recordings is one of the routes considered (Mineault et al., 2024). The bottleneck is data: brain recordings are collected at a much smaller scale than the data used to train AI models. With tens of hours of fMRI per participant for the same stimuli, CNeuroMod makes this “brain-tuning” feasible.

Brain-tuning first improves brain encoding itself. Fine-tuning SoundNet, a small audio network of about 2.5M parameters, on three seasons of `friends` improved brain encoding on a fourth, unseen season, beyond auditory and visual cortices, and individual models often matched or outperformed group models (Maelle Freteault et al., 2025). Language models fine-tuned with a brain alignment module on more than 50 hours of `friends` showed encoding gains that grew with model size (GPT-2 to LLaMA-2 7B) and with training duration (1–40 hours), and that generalized to held-out movies and participants (Bilgin et al., 2025). RABBiT, a compact audio-to-fMRI encoder with a brain-tuned speech backbone trained on `friends` (about 39 hours per participant), predicted responses to speech in 324 new participants from other datasets without any participant-specific data, better than group averages. Ten minutes of data from a new participant were enough to outperform per-participant linear models (Moussa and Toneva, 2026).

Brain-tuning also transfers to AI tasks. Brain-aligned SoundNet improved on the HEAR battery of auditory tasks, most for tasks with little training data, where it performed comparably to much larger models (Maelle Freteault et al., 2025). Brain-tuned language models better captured perceptual properties such as colour and shape (Bilgin et al., 2025), and brain-tuning a multimodal audio-video model on the superior temporal sulcus during `friends` improved sarcasm detection in sitcoms (Policzer, Braunstein, and Toneva, 2025). Brain organization can even serve as an architectural prior. The Platonic brain bridge hypothesis proposes that omni models, which process video, audio and text jointly, converge on brain-like representations. A mixture of encoders built on such models later ranked first on the post-challenge Algonauts 2025 out-of-distribution leaderboard. In the other direction, Brain-MoE assigns the experts of a frozen omni model to the seven canonical cortical networks, trains each on questions labelled by the network most engaged in `friends` fMRI, and raised held-out accuracy in all 15 model–benchmark pairs, by 6.4 percentage points on average (P. Zhang et al., 2026).

Brain-tuning is not yet a routine recipe. During the Algonauts 2025 challenge, one team fine-tuned language and vision backbones on the brain data. The gains were modest, and for a stimulus-tuned language model they did not carry over to the out-of-distribution films. The authors noted that a more comprehensive selection of hyperparameters could have helped, but was out of reach within the time and compute of the competition (Scholz et al., 2025). Downstream evaluation is the proper test of these approaches. Brain data will remain small compared to the parameter counts of modern models, so the relevant benchmark is not scale but data efficiency: how much a fixed, modest amount of brain data improves a model on tasks where training data are scarce, compared with controls of matched capacity, such as the random experts used for Brain-MoE. Direct fine-tuning is also only one way to use brain data to improve AI models. Brain-MoE uses it instead to structure a model and to label its training data, and such indirect uses remain largely unexplored. The depth of CNeuroMod per participant and the diversity of its tasks make it a testbed for these comparisons.

### 4. Brain Decoding

Brain decoding reverses the direction of encoding: it infers a stimulus or a cognitive state from a pattern of brain activity. Functional brain organization varies substantially across individuals, so decoders are usually trained on large groups of participants, at the cost of blurring individual signatures. Deeply sampled participants offer the alternative of training a decoder entirely within one brain, and CNeuroMod has enough repetitions of the same conditions to do so.

`hcptrt` puts this to the test on the Human Connectome Project task battery, a popular group decoding benchmark, repeated many times in each participant. Individual decoders classified single fMRI volumes (1.49 s) into 21 conditions, the setting closest to decoding a continuous, naturalistic experience in real time (Rastegarnia et al., 2023). With about 7 hours of data per participant, they approached the accuracy of group models trained on more than 1,000 hours from the original HCP sample. They also learned individual-specific features: accuracy dropped sharply when a decoder was applied to another participant, and models trained on the other participants did not match the participant’s own model.

Decoding is not limited to blocked designs. In `shinobi`, events annotated automatically from the emulator’s memory, such as player actions, killing an enemy or losing health, were modelled session by session, together with the `hcptrt` conditions of the same participants (Harel, Pinsard, et al., 2026b). A linear classifier separated 27 types of maps, with leave-one-session-out accuracy of 0.98 for killing an enemy and hitting, and above 0.9 for most other game events. Rare events were decoded less reliably, down to 0.36 for health losses in one participant, and errors mostly confused game events with each other or with the motor task. Different aspects of a single continuous game thus evoked patterns as distinct as those of separate cognitive tasks.

These studies decoded a closed set of conditions. The breadth of CNeuroMod opens larger decoding spaces in the same individuals: thousands of object images in `things` (St-Laurent et al., 2026), hours of continuous movies and dialogue in `friends` and `movie10`, and gameplay in `shinobi` and `mario`, where stimulus and behaviour are recorded frame by frame. Labels generated automatically from the stimuli can then define what to decode. In `friends`, the dialogue was labelled as positive, neutral or negative from the audio, with a speech emotion model, and from the subtitles, with text sentiment tools (Corsico et al., 2026). Acoustic and combined sentiment labels tracked activity in the salience and default mode networks better than subtitle-based labels, whose effects were weaker and more localized. Newly released and upcoming datasets add new benchmarks, such as word-level semantic decoding with `triplets`, built on a published set of word triplets with human similarity judgments (Borghesani et al., 2023), and working memory with `multfs`, amongst others.

### 5. Cognitive Neuroscience and Naturalistic Annotations

The research directions above use AI models to explain, predict or decode brain activity. CNeuroMod also supports classic cognitive neuroscience questions about perception, emotion, memory and language, increasingly asked with naturalistic stimuli. A movie or a game has no experimental design set in advance: it has to be recovered from the stimulus. Annotations, which describe what happens moment by moment, turn a naturalistic stimulus into a design that standard tools, such as the general linear model, can analyse.

Movies are a natural testbed for how the brain combines what is seen and heard. Comparing how well auditory and visual features predict each region over time revealed two complementary organizations: regions that switch between modalities, arranged in a posterior and an anterior “bow”, and an axis of regions represented by both modalities, from lateral occipital into temporal cortex (Pushpita and Wehbe, 2025). Functional connectivity during naturalistic viewing localized a compact, replicable subnetwork of parcels critical for multimodal integration (Fokin and Sherafati, 2025). Full-length movies also probe the timescale of integration: short clips aligned with perceptual and early language regions, and longer clips with higher-order integrative regions (Jindal et al., 2026).

Long narratives make it possible to follow the brain across an entire story. Hidden Markov models fitted to each participant’s six seasons of `friends` showed that each brain visits roughly forty-five recurring states, from ones active in nearly every episode to episode-specific ones. Episode content shifted which states were occupied, not which states existed, and the repertoire transferred to other social-narrative films (Chen et al., 2026). Emotional content can be annotated automatically, from the audio and subtitles of the dialogue (Corsico et al., 2026) (see Brain Decoding). A dedicated repository, still in development, friends.annotations, describes each half-episode watched in the scanner along several dimensions: automated transcription with speaker identity, edited fan-made transcripts, face positions of named characters, soundscape tags, predicted gaze locations, automated shot and manual scene segmentations, and summaries of episodes and characters. Such annotations let users test cognitive hypotheses, for instance about speakers, characters or scene changes, with standard analyses and without training AI models.

Controlled tasks complement these stimuli for language and memory. `harrypotter` reproduces, in five CNeuroMod participants, the word-by-word reading paradigm of an existing fMRI dataset. Brain encoding of a computational representation of composed, “supra-word” meaning found that hubs thought to process lexical meaning also maintain supra-word meaning (Toneva, Mitchell, and Wehbe, 2022). The same group also used `movie10` (*Hidden Figures*), together with movie data from the HCP, to show that a causal framework for comparing brain zones gives consistent inferences across datasets acquired by different labs (Toneva, J. Williams, et al., 2022). In `things`, participants performed a continuous recognition task in which each image was shown three times, within and across weekly sessions, and reported whether it was new or seen before, and how confident they were (St-Laurent et al., 2026). This supports the study of recognition memory over delays of weeks, in the same participants who watched the movies.

Games can be annotated without manual coding. In `shinobi` and `mario`, events such as player actions, kills or health losses are extracted from the emulator’s memory and released with the data, ready for event-related analyses (Harel, Pinsard, et al., 2026b). The 22 `mario` levels are also split into 313 short scenes, each labelled with the game design patterns it contains, such as gaps, enemy hordes or stairs, released as a standalone resource (Harel, Delhaye, et al., 2025). Scenes provide a unit of analysis for comparing gameplay and brain activity across attempts and participants.

### 6. Foundation Models and the Digital Brain

CNeuroMod was designed to answer a question that a sample of many people cannot: can a model reproduce one specific brain across a wide range of cognitive functions? This requires many hours of data from the same person, recorded under many different tasks. Individual models trained on CNeuroMod already predict brain activity for new stimuli, improve with more data from the same person, and often match or outperform group models. The next steps are to scale these models up and to extend them to new recording modalities, as outlined below, and to transfer them to new individuals (Efficient Transport).

Modelling is scaling up first. TRIBE, trained only on CNeuroMod, kept improving with more training data without reaching a plateau (d’Ascoli, Rapin, Benchetrit, Banville, et al., 2026). Its successor, TRIBE v2, aims to be a foundation model of brain responses to video, audio and language, which generalizes to new stimuli, tasks and participants. It combines CNeuroMod with three other deeply sampled datasets, and is evaluated on more than 1,000 hours of fMRI from 720 participants (d’Ascoli, Rapin, Benchetrit, Brooks, et al., 2026). CNeuroMod supplies most of its training fMRI, 268.7 of 451.6 hours, and is the only training dataset that combines video, audio and text. How much the other datasets add to the model’s performance has not been measured.

Data collection is scaling up as well. Building on CNeuroMod, the Digital Brain Project aims to “build a functional model of the human brain” from recordings acquired during complex, interactive tasks. Funded by Meta with US$15M, it will collect 15,000 hours of brain activity across nine teams, with “a few subjects over many sessions”, and release deidentified data in BIDS format. CNeuroMod is one of the participating teams, and its infrastructure of standardized formats, versioned datasets and reproducible pipelines provides a template for collecting and sharing data at this scale.

CNeuroMod is also expanding beyond fMRI. A magnetoencephalography (MEG) extension is about to be collected, with about 10 hours of MEG for each of five participants, covering most CNeuroMod tasks with a reduced set of stimuli. In addition, `sub-01` will complete the tasks of the Digital Brain Project with both EEG and MEG. fMRI resolves brain activity at the millimetre scale but over seconds, while MEG and EEG track it at the millisecond scale with coarser spatial precision. Recording the same tasks in the same individuals with these complementary modalities will make it possible to build individual brain models that generalize across recording modalities, as well as across stimuli and tasks.

### 7. Efficient Transport

Deep individual models raise the question of how to transfer them to a new person, for whom only a short recording is available. Optimal transport (OT) is a promising tool for this data-efficient alignment. OT finds the least costly way to move the functional signal of one brain onto another, as a soft matching between cortical locations with similar responses. Piecewise OT was among the best functional alignment methods for inter-subject decoding at the whole-brain scale (Bazeille et al., 2021). Fused unbalanced Gromov-Wasserstein (FUGW) matches cortical surfaces on their responses while penalizing distortions of each brain’s topography, and allows functional areas to differ in size between individuals (Thual, Tran, et al., 2022). Alignments computed from movie watching improved out-of-subject decoding of visual semantics by up to 75%, and beat single-subject decoders when less than 100 minutes of data were available for the new participant (Thual, Benchetrit, et al., 2023). The same tools compare brains with AI models: the soft matching distance uses OT to match the units of two systems of different sizes, voxel by voxel or neuron by neuron (Khosla and A. H. Williams, 2024), and a partial version leaves unreliable voxels unmatched (Kapoor, A. H. Williams, and Khosla, 2026).

CNeuroMod lends itself to these methods, which learn alignments from responses to shared stimuli. All participants watched the same movies, viewed the same images and played the same games, for tens of hours each. Each participant can therefore serve as a dense functional template: a new person, scanned during a short movie-watching session, is mapped onto it, and the individual model trained on hundreds of hours is reused with little new data. The same approach applies to other deeply sampled datasets that share stimuli with CNeuroMod, including those of the Digital Brain Project. It also turns a practical question into a testable one: how many minutes of data does a new individual need before a transferred model matches a model trained on their own data?

### Accessing the Data

Data from five of the six participants are open under a CC0 license and can be downloaded without registration; data from `sub-04` require a data transfer agreement (see Data Availability). Users clone the `cneuromod.all` meta-dataset, which downloads only metadata, then install the submodules they need (e.g. `friends/fmriprep`) and fetch file content selectively with `datalad get`, for instance a single participant or a single output space. Most analyses need only a small fraction of the databank, so selective retrieval is the norm. Submodules should be installed individually, not recursively. Step-by-step instructions are maintained at docs.cneuromod.ca, together with a documentation page for each dataset.

### Known Limitations

#### Few participants

CNeuroMod trades breadth for depth. Six participants support within-individual models and replication across individuals, but not inference on population-level variability, such as effects of age, sex or clinical status. Participants were healthy adults aged 31 to 47 at recruitment, and all were right-handed.

#### Held-out data

The fMRI responses to season 7 of `friends` are withheld as a test set for benchmark challenges. `mariostars` and `mario3` are not yet publicly released; subsets of both will be released for the Algonauts Project 2027 Challenge, with other subsets serving as its validation set.

#### Session-level irregularities

The number, order and timing of runs vary across participants and sessions. A few sessions deviate from the planned design: in `movie10`, segments that failed quality control were re-scanned in a later session, which breaks the continuity of the story, and in `things`, some sessions were run out of order, which alters the image repetition pattern for `sub-03` and `sub-06`. Each dataset’s README lists these cases and the sessions to exclude.

#### Single site and scanner

All data were acquired on the same 3T scanner with the same protocol. This removes site effects within the databank, but results may not transfer directly to data acquired with other scanners or sequences.

#### Data quality varies across tasks

Video-game datasets show the highest head motion and the lowest tSNR in the databank (Figure 4), and the 2 mm fMRI voxels carry substantial thermal noise. Physiological and eye-tracking recordings are not usable in every run; PhysPrep provides a run-level quality assessment for each physiological signal. The physiology hours reported in this paper are usable hours, weighted by the fraction of valid PhysPrep quality-control windows, and are lower than the hours acquired. For example, only about half of the `mario` ECG is usable.

**Figure 4.**
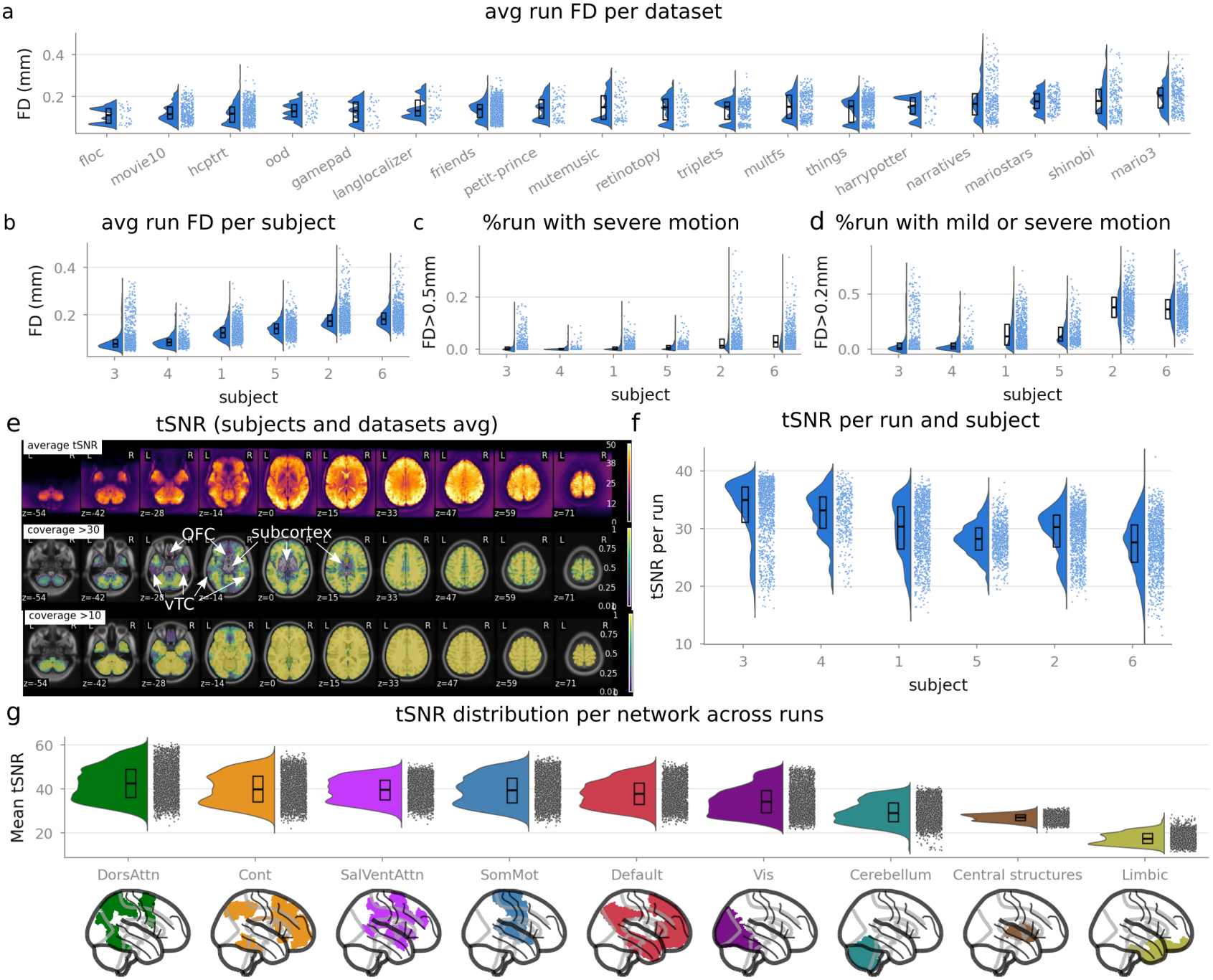
fMRI data quality across the CNeuroMod datasets. **(a)** Average run FD per dataset. **(b)** Average run FD per subject. **(c)** Percentage of runs with severe motion (mean FD >0.5 mm) per subject. **(d)** Percentage of runs with mild or severe motion (mean FD >0.2 mm) per subject. **(e)** Average tSNR maps across subjects and datasets (top), with voxelwise coverage maps thresholded at tSNR >30 (middle) and tSNR >10 (bottom); orbitofrontal cortex (OFC), ventral temporal cortex (vTC), and subcortex are annotated as regions of reduced coverage. **(f)** tSNR per run, by subject. **(g)** tSNR distribution per region group across runs (datasets with per-run tSNR maps), from best (Dorsal Attention) to worst (Limbic), with matching glass-brain maps of each region group below.

#### Preprocessing choices

fMRIPrep was run without slice-timing correction. Anatomical images (T1w, T2w, DWI and SWI) were not corrected for gradient non-linearity on the scanner, and this correction is not part of the released derivatives.

#### Stimulus copyright

Data recorded from participants are CC0, but some stimuli (movies, video games, audiobooks) remain under their original copyright, which restricts how they can be reused and redistributed.

### Recommended Practices

#### Start from the timeseries

The `timeseries` derivatives are fully preprocessed and ready for analysis. Each run is denoised, smoothed, standardized and saved as a 2D array (time × parcels or voxels) that plugs directly into machine learning pipelines. Four versions are provided: two parcellations in MNI space (the Schaefer 1,000-parcel atlas used in the Algonauts 2025 Challenge, and an atlas that adds subcortical and cerebellar parcels), and voxelwise signals in MNI space, aligned across participants, or in native space, within each participant’s grey matter.

#### Denoise custom pipelines

Users who start from the fMRIPrep outputs instead, for example to work on the cortical surface (fsLR-den-91k), receive data that are realigned but not denoised. They should regress a subset of the fMRIPrep confounds, which are correlated with each other, for instance with the `minimal` strategy of nilearn’s `load_confounds_strategy`. Because motion is low in most datasets, scrubbing is not recommended. Moderate spatial smoothing is advisable given the thermal noise of 2 mm voxels, with a kernel set by the hypotheses and analysis.

#### Check the dataset documentation

Each dataset README describes its design, its events and annotation files, and its known irregularities, such as sessions to exclude. Session indices follow acquisition order, not the order of the stimuli, so stimulus identity should be read from the event files. The release dashboard lists, run by run, which raw BOLD, physiological recordings, fMRIPrep outputs, tSNR, PhysPrep outputs and parcelled timeseries are available.

#### Pin the release

Report the `cneuromod.all` release used (e.g. `2020`), or the exact commit, so that the analysis can be reproduced against the same version of the databank.

#### Cite and acknowledge

Cite this paper together with the reference recommended on each dataset’s documentation page, and include the acknowledgement text given in the documentation.

## Data Availability

### Deposit and distribution

All CNeuroMod data are distributed as DataLad datasets (Halchenko et al., 2021) hosted under the `courtois-neuromod` GitHub organisation, with annexed file content served from an Amazon S3 fileserver. The meta-dataset cneuromod.all is the single entry point: it follows YODA principles and tracks every experimental paradigm as a top-level folder containing independent submodules for each data component (raw BIDS, fMRIPrep and sMRIPrep derivatives, MRIQC reports, PhysPrep physiological derivatives, and dataset-specific content). Dated release tags pin the state of all submodule pointers, so any published analysis can be reproduced against the exact version of the databank it used; this article describes release `2026.12`. The source of the article itself, which pins `cneuromod.all` and every analysis repository behind its figures and statistics, is available at `courtois-neuromod/cneuromod.paper` (release `preprint-v1`).

### Open access to five participants

Five of the six participants (`sub-01`, `sub-02`, `sub-03`, `sub-05`, `sub-06`) elected to share their data without restriction. These data are deposited on the Canadian Open Neuroscience Platform (CONP) (Harding et al., 2023) (, Basile et al. (2023)) and dedicated to the public domain under a CC0 1.0 Universal license, which places no restriction on redistribution or derivative works. No registration or agreement is required: the standard download procedure retrieves all CONP-hosted content and simply warns about the files that remain restricted.

### Registered access to the complete databank

Access to the complete databank, including the sixth participant, is granted through a registered-access procedure documented at cneuromod.ca/access. Applicants submit a brief description of their planned analyses and an inter-institutional data transfer agreement (DTA) signed both by the researcher responsible for the project and by a representative of their academic institution. Applications are reviewed by a data access committee; approved teams receive S3 credentials from the CNeuroMod data manager, which unlock the restricted content through the same DataLad interface.

### Downloading

Data are retrieved by cloning `cneuromod.all`, installing the submodules of interest, and fetching file content with `datalad get`; existing clones are updated with `datalad update -r --merge --reobtain-data`. Recursive installation of the full meta-dataset is discouraged, as submodules re-expose their own sub-submodules at differing versions for provenance tracking. Complete, up-to-date instructions — including prerequisites, credential setup, and partial-download recipes — are maintained at docs.cneuromod.ca. The availability of each run (raw BOLD and physiology, fMRIPrep outputs, tSNR, PhysPrep outputs and parcelled timeseries) is tracked on the release dashboard at stats.cneuromod.ca.

### Ethics

The Courtois NeuroMod project was approved by the research ethics board of the CIUSSS du Centre-Sud-de-l’Île-de-Montréal, most recently renewed on 21 October 2022 by the Comité d’éthique de la recherche — Vieillissement et neuroimagerie (CER-VN) under project number CER VN 18-19-22. All participants gave written informed consent, and consented explicitly to the public sharing of their data under the terms described above. The consent forms (English and French) and the project description are available from the project documentation; the formal ethics authorisation letter is available upon request.

## Code Availability

CNeuroMod treats reproducibility as a property of the data assets themselves, not only of the analyses built on them. Code, software environments and data are versioned together in DataLad datasets (Halchenko et al., 2021), the derivatives most used for machine learning carry standard dataset metadata, and every analysis in this article was run with the same lightweight framework. All of these repositories also document their conventions in a form that coding agents can read.

### Versioned data assets

The databank is organised according to the YODA principles (Wagner et al., 2023): each component (a raw BIDS dataset, an fMRIPrep derivative, a set of extracted timeseries) is an independent DataLad dataset that declares its own inputs, code and software environment as nested subdatasets. A derivative such as `hcptrt/fmriprep` contains its inputs under `sourcedata/` (the raw `hcptrt` BIDS dataset, the `anat.smriprep` anatomical derivatives and TemplateFlow templates), the scripts and configuration files used to process each session under `code/`, and the container images of the processing software under `containers/` (a subdataset of the ReproNim containers collection). Each subdataset is pinned to an exact commit, and its file content is addressed by checksum through git-annex. The same structure repeats at every step: the timeseries datasets, for instance, pin both the fMRIPrep derivatives they were extracted from and the version of the extraction library. Following any file back through these pins leads to the raw data, and the release tags of `cneuromod.all` (see Data Availability) freeze this whole graph at a given point in time.

Processing steps were executed with `datalad run`, which records each computation as a git commit. The commit message holds a machine-readable record of the command, its inputs, the container image it ran in, its outputs and its exit status, as in this excerpt of the record that produced one fMRIPrep session (command abridged and wrapped for readability):

~~~
{
  "cmd": "containers/scripts/singularity_cmd run
          containers/images/bids/bids-fmriprep--20.2.5.sing
          -w ./workdir --participant-label 03
          --anat-derivatives ./sourcedata/smriprep
          --bids-filter-file
          code/fmriprep_study-hcptrt_sub-03_ses-011_bids_filters.json
          --output-spaces MNI152NLin2009cAsym T1w:res-iso2mm
    ... sourcedata/hcptrt ./ participant",
  "extra_inputs": [
    "containers/images/bids/bids-fmriprep--20.2.5.sing"
  ],
  "inputs": [
    "sourcedata/hcptrt/sub-03/ses-011/func/",
    "sourcedata/smriprep/sub-03/anat/",
    "..."
  ],
  "outputs": ["."],
  "exit": 0
}
~~~

dataset, this record captures the complete state of the computation, and `datalad rerun` can repeat it. Provenance is preserved over the whole life cycle of an asset: when data from new sessions are added or a derivative is regenerated, the new outputs are recorded as new commits, and every earlier state remains available. Older derivatives produced before this practice was adopted have no recorded command; for these, the code and input versions are still pinned, but the exact invocation is not.

### Machine-learning-ready timeseries

Every timeseries dataset (see Data Record) is a valid Croissant 1.1 dataset (Akhtar et al., 2024). Croissant is the MLCommons metadata standard for machine-learning datasets, built on schema.org. A `metadata.json` file at the root of each dataset describes its license, its files, and one record set per spatial representation (the individual `cneuromod26` and group-level Schaefer 1,000-parcel atlases (Schaefer et al., 2018), and voxel-wise timeseries in MNI and native space). Each record links a subject and run identifier to the HDF5 array of the run’s timeseries, the parcellation it was extracted with and the matching grey-matter mask. These datasets can therefore be read with generic Croissant loaders such as `mlcroissant`, indexed by dataset search engines, and consumed by machine-learning frameworks without any CNeuroMod-specific code.

### Reproducible analyses

The analyses and figures of this article were produced with airoh, a Python package of reusable invoke tasks, and its project template airoh-project. The framework was developed in part for this project and applies a small set of consistent principles. Every repository separates inputs (`source_data/`) from computed results (`output_data/`), and exposes the same commands. `invoke fetch` retrieves the inputs (DataLad subdatasets, git submodules or files), pinned to the versions the analysis was run on. `invoke run` then executes the full pipeline offline from what is on disk, and never pulls data on its own. Steps are skipped when their outputs already exist, `invoke run --force` regenerates everything from scratch, a smoke mode checks the pipeline end to end on a small subset, and, in most repositories, `invoke verify` checks that code, configuration, data and documentation still agree. Heavy computation lives in Python modules; notebooks only turn the computed results into figure panels. The repositories, and the figures they generate, are:

- the depth-versus-breadth comparison of dense neuroimaging datasets (Figure 1): `courtois-neuromod/cneuromod.all.comparison`;
- the per-subject data volume across CNeuroMod datasets (Figure 2) and all dataset statistics quoted in the text: `courtois-neuromod/cneuromod.all.statistics`;
- fMRI data quality (Figure 4): `courtois-neuromod/cneuromod.all.qa_figures`;
- grey matter stability (Figure 5): `courtois-neuromod/anat.stability_grey_matter`;
- connectome stability and state dependence (Figure 6): `courtois-neuromod/cneuromod.all.connectome`
- data reuse (Figure 7): `courtois-neuromod/cneuromod.all.reuse_stats`.

**Figure 5.**
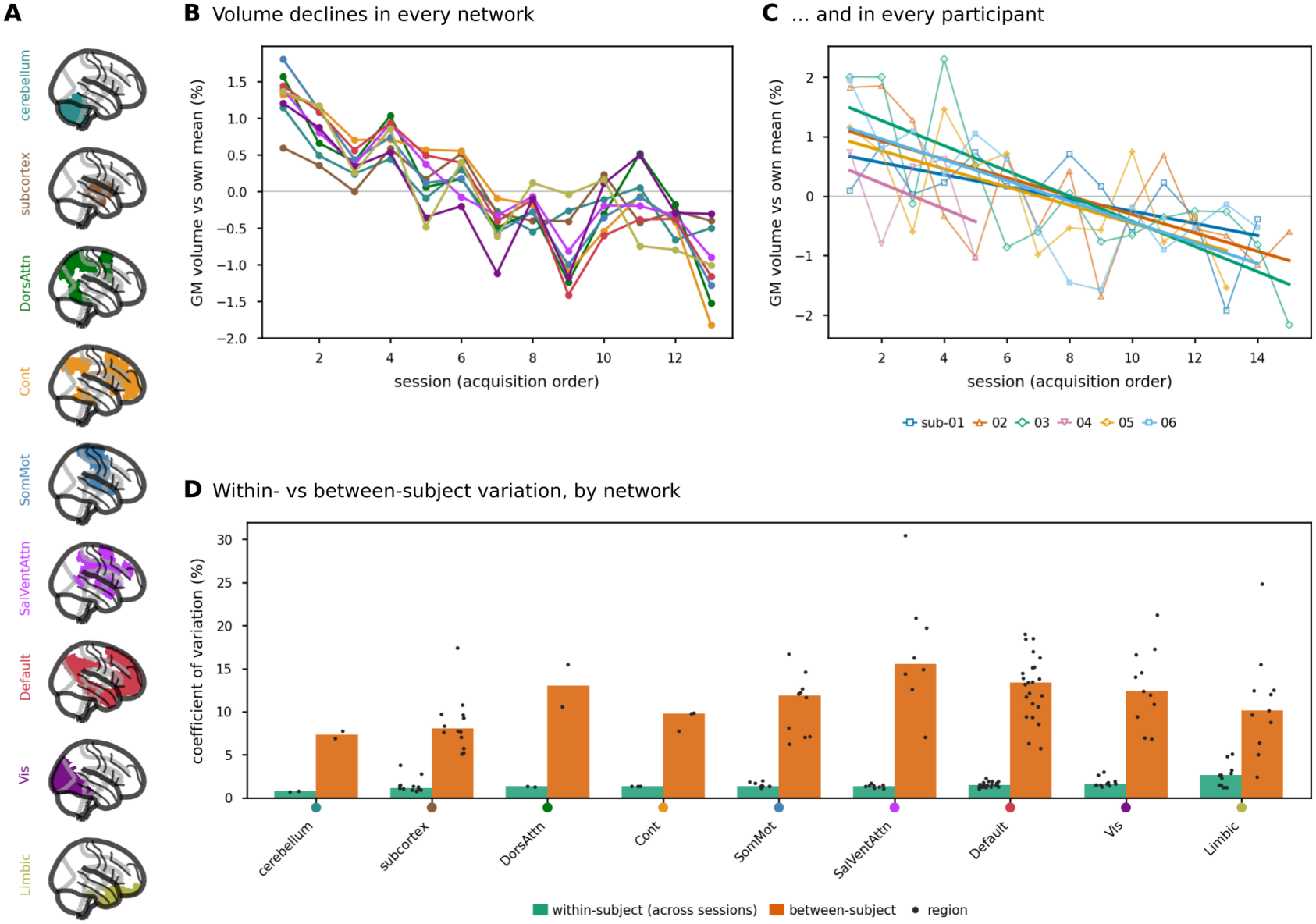
Grey-matter volume is highly stable within each individual across years of repeated scanning, with a small, consistent decline. Volumes come from the longitudinal FreeSurfer stream for 84 regions (68 Desikan cortical regions, 14 subcortical structures and 2 cerebellar cortices), each cortical region coloured by the Yeo-7 network covering most of its voxels in native space. **(A)** Network key: sagittal glass brains showing the extent of each network in the MNI group atlas, stacked from most to least stable (median within-subject CV over regions, panel D); colours are used consistently throughout the figure. The maps are for orientation only, as the analysed regions are defined in each participant’s native space. **(B)** Grey-matter volume per session as percent deviation from each participant’s own mean for that region, averaged over the regions of a network, then over participants; only sessions reached by at least five participants are shown. The x axis is session order, and no time interval is implied. **(C)** The same deviation per participant, averaged over all regions, with each participant’s least-squares line (thick). **(D)** Coefficient of variation of regional volume across sessions within a participant, averaged over participants (green), and across participants’ mean volumes (orange); bars show the median over the network’s regions, and dots individual regions.

**Figure 6.**
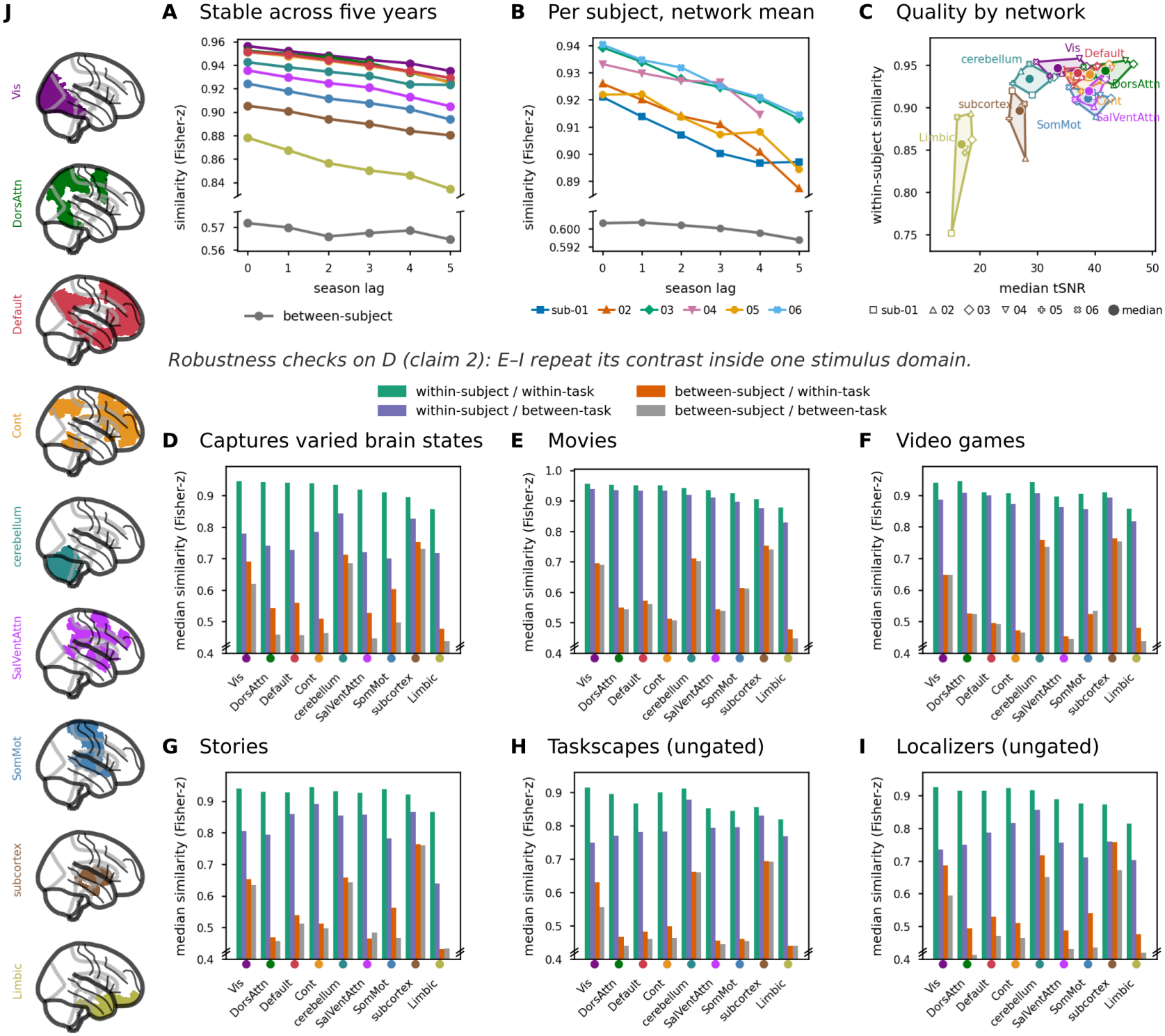
Functional connectomes from six deeply sampled individuals are stable across five years, sensitive to cognitive context, and informative in every network. **(J)** Network key: sagittal glass brains showing the anatomical extent of each of the 9 networks, stacked in decreasing order of stability over seasons (panel A); colors are used consistently throughout the figure, and panels D–I share this order. **(A)** Within-subject connectome similarity in `friends` as a function of season lag, one line per network, against the between-subject curve (grey). **(B)** The same within-subject curves averaged over networks, one line per participant. **(C)** Within-subject similarity against median per-network tSNR; open markers show individual participants, filled dots the network medians. **(D)** Median similarity for within-subject/within-dataset, within-subject/between-dataset, between-subject/within-dataset, and between-subject/between-dataset session pairs, per network. **(E–I)** The within- vs. between-task contrast of panel D repeated within a single stimulus domain — **(E)** movies, **(F)** video games, **(G)** stories, **(H)** taskscapes and **(I)** functional localizers; (H) and (I) include sessions below the 30-minute gate. Axes in (A), (B) and (D–I) are truncated, with the break marked on the frame.

**Figure 7.**
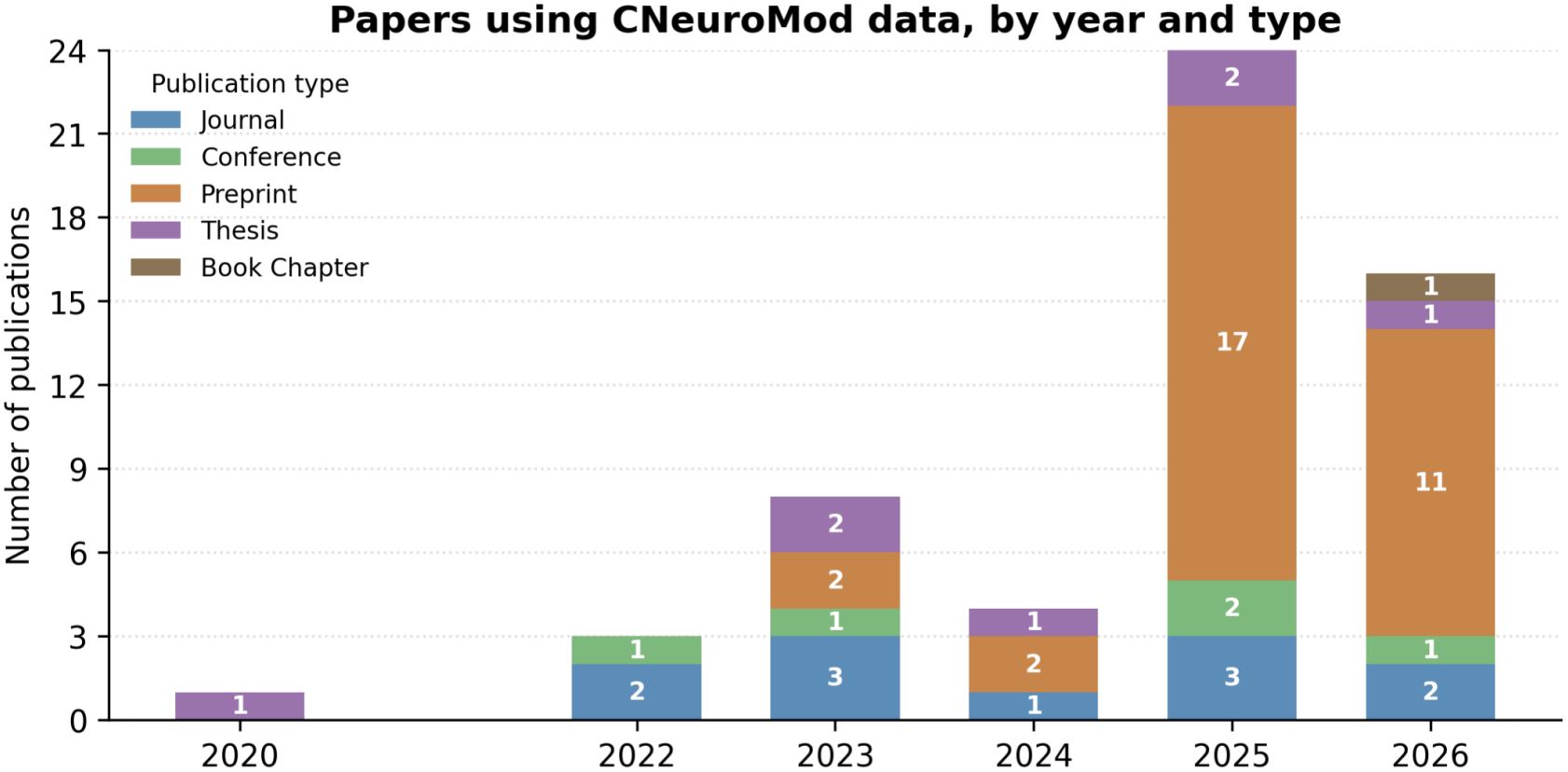
Reuse of the CNeuroMod dataset. Number of papers using CNeuroMod data, by year and publication type (journal article, conference paper, preprint, thesis, book chapter), computed from the curated reference list of the `cneuromod.all` repository. Each entry of the list is counted once, under its own type, so a thesis and the journal articles it includes are counted as separate entries. Undated entries are not shown.

The manuscript itself is part of this chain. It is a Jupyter Book (courtois-neuromod/cneuromod.paper) that includes each analysis repository as a git submodule; the version presented here is release `preprint-v1`, built against `cneuromod.all` release `2026.12`. No statistic is typed into the text: dataset, subject and hour counts are read at build time from the tables of the statistics repository, which are generated from a recorded commit of `cneuromod.all`. Rebuilding the article after a new data release therefore updates every number and figure consistently.

### Documentation for coding agents

`cneuromod.all`, the airoh template and every analysis repository listed above include a detailed `CLAUDE.md` file. These files are written for coding agents. They describe the repository’s architecture and commands, and they spell out the conventions and pitfalls that are not obvious from the code: for instance, that submodules of `cneuromod.all` must never be installed recursively, that unretrieved files appear as broken git-annex symlinks, which metadata fields are generated by continuous integration and must not be edited by hand, and how analysis tasks are named, cached and cleaned. With this documentation and the Croissant metadata of the timeseries, both the data and the code can be used directly by AI coding assistants. This lowers the cost of building new analyses and machine-learning pipelines on CNeuroMod.

## Acknowledgements, Author Contributions, Funding & Competing Interests

## Acknowledgements

We are deeply grateful to the participants who volunteered their time for the extensive naturalistic and controlled scanning sessions that make up this dataset.

## Author Contributions

Author contributions are reported per author using the CRediT taxonomy, each role being followed by the datasets it applies to (`core` is the project’s core activities, across datasets; `paper` is this manuscript). The recap below is generated from the `contributors.json` file of each dataset in the CNeuroMod repository (https://github.com/courtois-neuromod/cneuromod.all) and is also rendered in the CNeuroMod documentation (https://docs.cneuromod.ca). The author list, with ORCID and affiliations, is on the title page.

- **Julie A. Boyle**: Conceptualization (core, paper, anat, emotion-videos, floc, friends, hcptrt, hearing, mario, mariostars, movie10, petit-prince, retinotopy, things, triplets); Data curation (core, anat, floc, friends, gamepad, harrypotter, hcptrt, movie10, mutemusic, ood, retinotopy, shinobi, things); Funding acquisition (core, emotion-videos, hearing); Investigation (core, anat, floc, friends, gamepad, harrypotter, hcptrt, movie10, multfs, mutemusic, ood, petit-prince, retinotopy, shinobi, things); Methodology (core, anat, friends, hcptrt, hearing, mario, mario3, mariostars, movie10, shinobi); Project administration (core, paper, anat, emotion-videos, floc, friends, gamepad, harrypotter, hcptrt, hearing, langlocalizer, mario, mario3, mariostars, movie10, multfs, mutemusic, narratives, ood, petit-prince, retinotopy, shinobi, things, triplets); Resources (core, emotion-videos, hearing, langlocalizer, multfs, narratives, triplets); Validation (core, floc, retinotopy, things); Writing – original draft (paper); Writing – review & editing (hcptrt, hearing, movie10, shinobi).
- **Basile Pinsard**: Conceptualization (core, paper, anat, emotion-videos, floc, friends, retinotopy, things); Data curation (core, paper, anat, emotion-videos, floc, friends, gamepad, harrypotter, hcptrt, langlocalizer, mario, mario3, mariostars, movie10, multfs, mutemusic, narratives, ood, petit-prince, retinotopy, shinobi, things, triplets); Formal analysis (paper); Investigation (core, anat, floc, friends, gamepad, harrypotter, hcptrt, mario, mario3, mariostars, movie10, ood, petit-prince, retinotopy, shinobi, things); Methodology (core, anat, floc, gamepad, harrypotter, mario, mario3, mariostars, movie10, ood, petit-prince, retinotopy, shinobi, things); Project administration (core, emotion-videos, floc, langlocalizer, mario, mario3, mariostars, multfs, narratives, retinotopy, things, triplets); Resources (core, friends, hcptrt); Software (core, floc, friends, harrypotter, hcptrt, langlocalizer, movie10, mutemusic, narratives, ood, petit-prince, retinotopy, shinobi, things, triplets); Validation (core, harrypotter, hcptrt); Visualization (paper); Writing – original draft (paper); Data processing (paper).
- **Marie St-Laurent**: Conceptualization (paper, friends, ood); Data curation (paper, emotion-videos, floc, friends, langlocalizer, mario, mario3, mariostars, multfs, narratives, ood, petit-prince, retinotopy, shinobi, things, triplets); Formal analysis (paper); Investigation (floc, friends, langlocalizer, multfs, retinotopy, things, triplets); Methodology (floc, friends, ood, retinotopy, things); Project administration (langlocalizer, multfs, narratives, ood, triplets); Software (emotion-videos, floc, friends, langlocalizer, mario, mario3, mariostars, multfs, narratives, retinotopy, shinobi, things, triplets); Validation (floc, friends, mario, mario3, mariostars, retinotopy, shinobi, things); Visualization (paper, emotion-videos); Writing – original draft (paper); Writing – review & editing (emotion-videos, floc, retinotopy, things); Data processing (paper).
- **Himanshu Aggarwal**: Methodology (gamepad); Writing – review & editing (paper).
- **Pouya Bashivan**: Conceptualization (multfs); Funding acquisition (multfs); Supervision (multfs); Writing – review & editing (paper, multfs).
- **Isil P. Bilgin**: Conceptualization (langlocalizer, triplets); Data curation (langlocalizer, triplets); Formal analysis (langlocalizer, triplets); Investigation (langlocalizer, triplets); Methodology (langlocalizer, triplets); Software (langlocalizer, triplets); Visualization (langlocalizer, triplets); Writing – original draft (langlocalizer, triplets); Writing – review & editing (paper).
- **Arnaud Bore**: Data curation (anat, hcptrt); Investigation (anat, hcptrt); Methodology (anat); Software (hcptrt); Writing – review & editing (paper).
- **Valentina Borghesani**: Conceptualization (floc, langlocalizer, narratives, things, triplets); Methodology (floc, langlocalizer, narratives, things, triplets); Supervision (hcptrt, langlocalizer, triplets); Validation (hcptrt); Writing – review & editing (paper, hcptrt, langlocalizer, triplets).
- **Simona M. Brambati**: Conceptualization (langlocalizer, triplets); Supervision (langlocalizer, triplets); Writing – review & editing (paper, langlocalizer, triplets).
- **Julien Cohen-Adad**: Conceptualization (anat); Data curation (anat); Investigation (anat); Methodology (anat); Writing – review & editing (paper).
- **André Cyr**: Data curation (shinobi); Investigation (shinobi); Methodology (gamepad); Resources (shinobi); Software (gamepad, shinobi); Writing – review & editing (paper).
- **Emilie Dessureault**: Conceptualization (anat); Data curation (anat, friends, mario, mario3, mariostars, movie10, shinobi); Investigation (anat, friends, mario, mario3, mariostars, movie10, shinobi); Methodology (anat); Project administration (core, anat, friends, mario, mario3, mariostars, movie10, shinobi); Writing – review & editing (paper).
- **Elizabeth DuPre**: Data curation (floc, langlocalizer, retinotopy, things); Formal analysis (emotion-videos, things); Investigation (floc, retinotopy, things); Software (floc, langlocalizer, retinotopy, things); Validation (floc, hcptrt, movie10, retinotopy, things); Writing – review & editing (paper, langlocalizer, things).
- **Nicolas Farrugia**: Conceptualization (mutemusic); Methodology (mutemusic); Supervision (mutemusic); Writing – review & editing (paper).
- **Eddy Fortier**: Formal analysis (hearing); Investigation (hearing); Methodology (hearing); Project administration (hearing); Software (hearing); Visualization (hearing); Writing – original draft (hearing); Writing – review & editing (paper, hearing).
- **Maëlle Freteault**: Conceptualization (mutemusic); Data curation (friends, mario, mario3, mariostars, mutemusic); Formal analysis (mutemusic); Investigation (friends, mario, mario3, mariostars, mutemusic); Methodology (mutemusic); Software (mutemusic); Validation (friends); Writing – original draft (mutemusic); Writing – review & editing (paper).
- **Adrian Fuente**: Conceptualization (hearing); Investigation (hearing); Methodology (hearing); Supervision (hearing); Writing – review & editing (paper, hearing).
- **Alessandro T. Gifford**: Conceptualization (ood); Data curation (ood); Methodology (ood); Validation (ood); Writing – review & editing (paper).
- **Yann Harel**: Conceptualization (gamepad, mario, shinobi); Data curation (gamepad, mario, mario3, mariostars); Investigation (gamepad, mario, mario3, mariostars); Methodology (gamepad, mario, mario3, mariostars, shinobi); Validation (mario, mario3, mariostars, shinobi); Writing – review & editing (paper, shinobi).
- **Martin N. Hebart**: Conceptualization (floc, retinotopy, things); Data curation (floc, retinotopy, things); Investigation (floc, retinotopy, things); Methodology (floc, retinotopy, things); Software (floc, retinotopy, things); Supervision (floc, retinotopy, things); Validation (floc, retinotopy, things); Writing – review & editing (paper, floc, retinotopy, things).
- **Takuya Ito**: Conceptualization (multfs); Methodology (multfs); Supervision (multfs); Writing – review & editing (paper, multfs).
- **Karim Jerbi**: Methodology (gamepad); Writing – review & editing (paper).
- **Xiaoxuan Lei**: Conceptualization (multfs); Data curation (mario, mario3, mariostars, multfs); Formal analysis (multfs); Investigation (mario, mario3, mariostars, multfs); Methodology (multfs); Software (multfs); Visualization (multfs); Writing – original draft (multfs); Writing – review & editing (paper, multfs).
- **François Lespinasse**: Data curation (anat, friends, harrypotter, shinobi); Investigation (anat, friends, harrypotter, shinobi); Writing – review & editing (paper).
- **François Paugam**: Data curation (anat, friends, harrypotter, mario, mario3, mariostars, shinobi); Investigation (anat, friends, harrypotter, mario, mario3, mariostars, shinobi); Methodology (harrypotter); Software (harrypotter); Validation (friends, harrypotter, mario, mario3, mariostars, shinobi); Writing – review & editing (paper).
- **Marie-Ève Picard**: Conceptualization (emotion-videos); Data curation (anat, emotion-videos, friends, harrypotter, mario, mario3, mariostars, movie10, shinobi); Formal analysis (emotion-videos); Investigation (anat, emotion-videos, friends, harrypotter, mario, mario3, mariostars, movie10, shinobi); Methodology (emotion-videos); Software (emotion-videos); Visualization (emotion-videos); Writing – original draft (emotion-videos); Writing – review & editing (paper, emotion-videos).
- **Ana Fernanda Ponce**: Methodology (gamepad); Writing – review & editing (paper).
- **Motahareh Pourrahimi**: Data curation (mario, mario3, mariostars); Investigation (friends, mario, mario3, mariostars); Writing – review & editing (paper).
- **Pierre Rainville**: Conceptualization (emotion-videos); Supervision (emotion-videos); Writing – review & editing (paper).
- **Pravish Sainath**: Data curation (anat, friends, harrypotter, shinobi); Investigation (anat, friends, harrypotter, shinobi); Writing – review & editing (paper).
- **Katja Seeliger**: Software (floc, retinotopy, things); Validation (floc, retinotopy, things); Writing – review & editing (paper).
- **Bertrand Thirion**: Conceptualization (gamepad, petit-prince); Methodology (gamepad); Resources (petit-prince); Writing – review & editing (paper).
- **Mariya Toneva**: Conceptualization (harrypotter, narratives); Methodology (harrypotter, narratives); Writing – review & editing (paper).
- **Leila Wehbe**: Conceptualization (harrypotter); Methodology (harrypotter); Writing – review & editing (paper).
- **Lune Bellec**: Conceptualization (core, paper, anat, emotion-videos, floc, friends, gamepad, langlocalizer, multfs, mutemusic, narratives, ood, petit-prince, retinotopy, things, triplets); Data curation (core, paper, floc, retinotopy, things); Formal analysis (paper); Funding acquisition (core, emotion-videos, hearing, langlocalizer, multfs, mutemusic, narratives, ood, petit-prince, triplets); Investigation (core, floc, retinotopy, things); Methodology (core, anat, floc, friends, gamepad, hcptrt, hearing, mario, mario3, mariostars, movie10, mutemusic, retinotopy, shinobi, things); Project administration (core, emotion-videos, floc, gamepad, langlocalizer, multfs, narratives, retinotopy, things, triplets); Resources (core, emotion-videos, langlocalizer, multfs, narratives, triplets); Supervision (core, emotion-videos, hearing, langlocalizer, multfs, mutemusic, narratives, ood, petit-prince, triplets); Validation (core, floc, friends, retinotopy, things); Visualization (paper); Writing – original draft (paper); Writing – review & editing (hcptrt, hearing, langlocalizer, movie10, multfs, ood, shinobi, triplets).

### Funding Sources

The Courtois NeuroMod project was made possible by a 6.3M CAD (2018–23, PI Bellec) donation from the Courtois Foundation. These funds are administered by the Fondation Institut Gériatrie Montréal (FIGM), part of CIUSSS du Centre-Sud-de-l’île-de-Montréal, as well as the Université de Montréal. Courtois NeuroMod also includes support for two separate consortia: CIMAQ (early identification of Alzheimer’s disease) and PRISME (looking for brain correlates of the evolution of symptoms in individuals with psychosis), based at the Institut Universitaire en Santé Mentale de Montréal (IUSMM). Individual datasets acknowledge additional funding:

- **NSERC (RGPIN-2025-06022)**: emotion-videos.
- **FRQNT (scholarship to Marie-Ève Picard)**: emotion-videos.
- **Institut de valorisation des données (IVADO)**: langlocalizer, narratives, triplets.

